# STARE enables whole-slide multiplexed immunofluorescence on conventional microscopes by bounded-memory non-rigid registration

**DOI:** 10.64898/2026.12.16.774206

**Authors:** Valerio Fassi, Carolina Borriero, Ambra Dondi, Alessio Chiodin, Micaela Compagnoni, Gianmaria Frigè, Susanna Chiocca, Paolo Bossi, Luca Mazzarella, Massimo Barberis, Simona Rodighiero, Yinxiu Zhan

## Abstract

Iterative staining and stripping on a conventional microscope or scanner measures tens of markers on one whole-slide section but slide repositioning leads to misalignment between rounds. Joining rounds into single-cell profiles requires non-rigid registration at nuclear precision, and existing methods hold the whole slide in memory or require a GPU. Here we present STARE, which measures local displacements tile by tile and fits them into one continuous displacement field, so that memory per task is set by a fixed window. Across 64 round pairs from eight cases, STARE reached a significantly higher matched-pair nuclear Dice than VALIS, PALOM, DeeperHistReg and ASHLAR in every case, with no task above 2.4 GB of memory and no GPU. MIRAGE, a Nextflow pipeline, runs STARE from raw images to single-cell tables, and FlowPath gates phenotypes hierarchically in QuPath. We applied STARE and MIRAGE to the 18-marker profiles of eight laryngeal and hypopharyngeal carcinomas and showed that immune-cell fractions recapitulated matched RNA-seq.

## Introduction

Multiplexed immunofluorescence (mIF) on whole-slide images (WSIs) maps the tumor immune microenvironment at single-cell resolution^1,2^. Instrument-based platforms (CODEX/PhenoCycler^3^, COMET/seqIF^4^, Orion^5^, MACSima^6^ and CellScape^7^, among others) reach 20 to more than 100 markers on one section. They keep the slide on one stage between cycles or acquire all channels in one pass. Cycle-to-cycle alignment is therefore essentially rigid and handled inside the instrument. The assay is tied to that instrument. Iterative staining, imaging and stripping on a conventional microscope reaches the same marker range on one section^8–10^. In this approach, every round is a separate whole-slide acquisition. Between rounds the slide is unmounted, stripped and re-mounted, so consecutive rounds can be translated, rotated and locally deformed. Per-cell measurements from all rounds can be joined into one multi-marker profile only after each moving round is registered onto one reference round at single-cell precision. A nuclear counterstain, re-imaged in every round, serves as the shared channel.

Existing tools either assume aligned input or register separately acquired WSIs at a memory that grows with image size. MCMICRO builds on ASHLAR^11^. ASHLAR registers the cycles of one acquisition run from raw microscope fields of view (FOVs) with one rigid translation per FOV and does not estimate deformation^12^. Sopa and steinbock expect pre-aligned input^13,14^. VALIS combines rigid, non-rigid and optionally micro-registration^15^, and on our WSIs it holds up to ∼50 GB of memory. PALOM refines a global affine alignment with one whole-pixel translation per 2,048 px block on our slides, so it models no deformation within a block and leaves sub-pixel misalignment inside each block uncorrected^16^. DeeperHistReg estimates one dense displacement field at 1.6 µm per working pixel on our slides (one-fifth of full resolution), so it cannot estimate displacement that varies below that scale^17,18^. Tile- and patch-based schemes have been used to limit memory. Lotz et al. registered gigapixel hematoxylin and eosin (H&E) and immunohistochemistry serial sections non-linearly at low resolution and then refined 4,096 px overlapping patches independently, with the patch size set by the available memory and the patch displacement fields blended linearly across their overlaps^19^. For separately acquired cyclic mIF rounds, no method has been shown to reach the accuracy of whole-slide non-rigid registration at full resolution on CPUs with per-task memory set by a fixed window rather than by the image size.

Here we present STARE (scalable tile-parallel alignment by robust estimation), a tile-based method for non-rigid registration of separately acquired mIF rounds, and MIRAGE, a Nextflow pipeline^20^ that runs it from raw images to single-cell tables. We adapted an iterative protocol on a conventional wide-field microscope acquiring 18 markers over nine rounds on a single section. STARE measures local displacements of the DAPI channel tile by tile and solves them slide-wide^21^ into one continuous displacement field, so that the memory of each tile task is set by a fixed window. We scored registration by matched-pair nuclear Dice on segmentations of each round’s own unregistered image. In all eight cohort cases, STARE reached significantly higher matched-pair nuclear Dice and a lower residual centroid distance than VALIS, PALOM, DeeperHistReg and ASHLAR. On the same slides, its largest registration job peaked at 0.7 GB per case, about 40-fold below VALIS, at the price of about 2.8-fold more CPU time (medians of the per-case ratios). MIRAGE runs STARE between illumination correction^22^ and segmentation^23–25^, quantifies each cell and writes QuPath and SpatialData outputs^26,27^. FlowPath, a QuPath extension, calls phenotypes by sequential hierarchical gating. Applied to eight laryngeal and hypopharyngeal squamous-cell carcinomas with matched RNA-seq^28^, MIRAGE and FlowPath quantified five marker-positive immune fractions that recapitulated the expression of the marker genes.

## Results

### Iterative mIF yields separately acquired rounds that must be registered

To measure 18 protein markers on one section with a wide-field microscope using three fluorescence channels, we adapted published iterative immunofluorescence protocols^8,29^ in which the same section is stained, imaged and stripped in each round (Fig. 1a). Each round uses two antibodies plus a DAPI counterstain that is re-imaged in every round. Nine rounds therefore yield 18 markers (Fig. 1b; Extended Data Fig. 1). The panel was chosen to profile the immune infiltrate: CD45 marks all immune cells, CD3, CD8, CD4 and FOXP3 resolve T-cell subsets, CD56 and GZMB mark natural killer and cytotoxic cells, CD163 and CD14 mark myeloid cells; pan-cytokeratin, vimentin and αSMA separate tumor and stroma. Additional markers capture tumor-associated features and immune checkpoint expression, including p53, ARID1A, L1CAM, PD-1, PD-L1 and CD74 (Extended Data Fig. 1). Autofluorescence was quenched before the first round (Extended Data Fig. 2). To test for carryover, we incubated two sections with secondary antibodies only after every stripping step and detected no marker-specific fluorescence above background in any of the nine rounds (Extended Data Fig. 3). This indicates that each round reports only the antibodies of its own round.

**Fig. 1.**
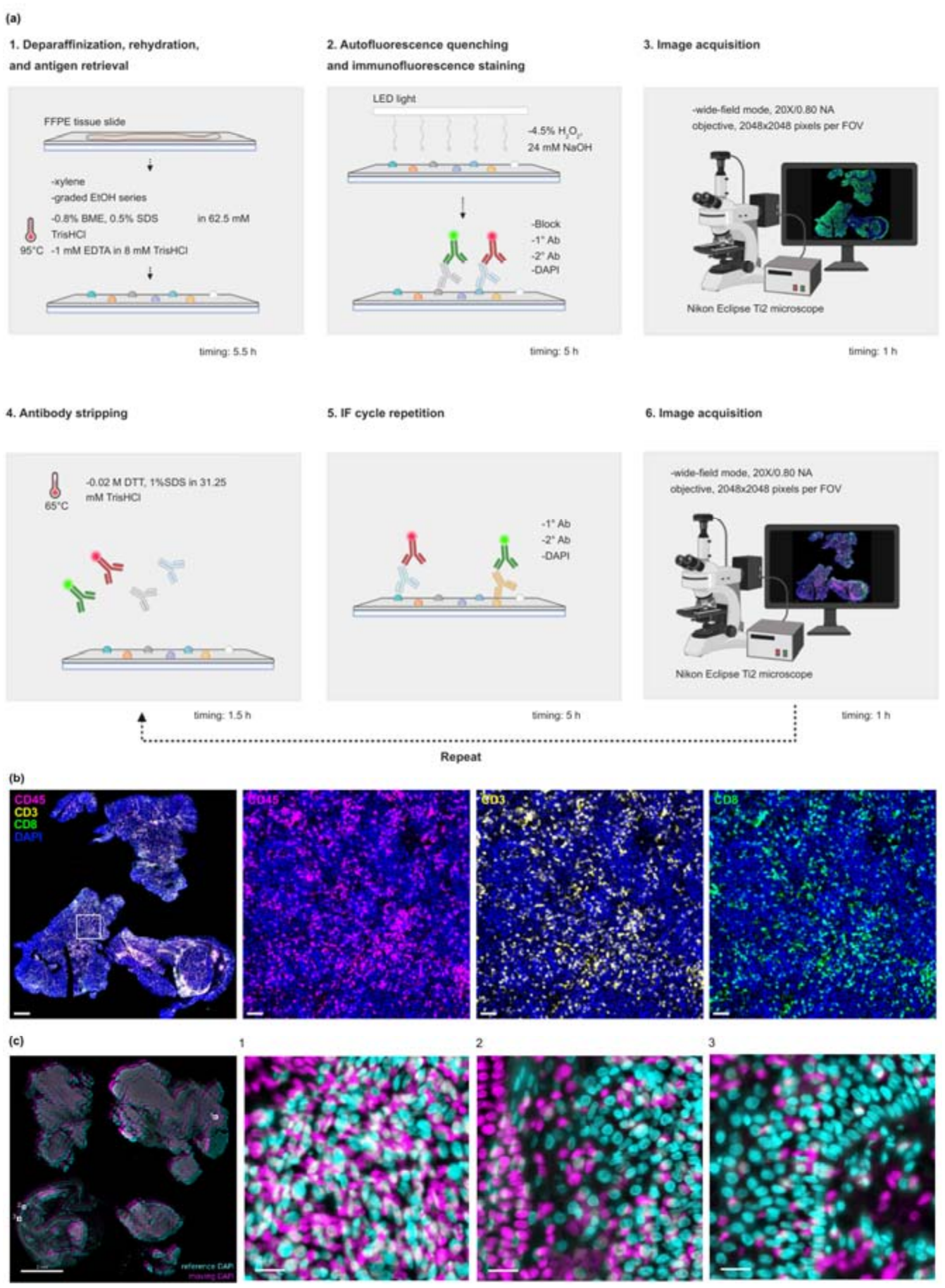
Iterative single-section mIF and the registration problem. **a**, Schematic of iterative staining, imaging and stripping. The same section passes through nine rounds. Autofluorescence is quenched under LED light before the first staining (step 2). Each round stains two antibodies plus DAPI, and DAPI is re-imaged in every round. Nine rounds give 18 markers. **b**, Representative multi-round images. Left, whole section with DAPI (blue) and three immune markers from three rounds (CD45, magenta; CD3, yellow; CD8, green) pseudo-colored; right, the boxed field as single-marker images. Scale bar, 500 µm. **c**, Two-color DAPI overlay of a reference **round (cyan) and a moving round** (magenta) of the same section before registration: left, whole section with three boxed fields; right, enlargements 1-3. Nuclei of the two rounds are offset by translation, rotation and local deformation that vary across the section. Scale bars, 2 mm (whole section) and 50 µm (enlargements).

Since the same physical cells are imaged in every round, per-cell measurements from the nine rounds can be joined into one 18-marker profile once the rounds share a coordinate space. In our protocol the slide is unmounted, stripped and re-mounted between rounds. In a DAPI overlay of a reference round and a moving round, we observed translation, rotation and local deformation that varied across the section (Fig. 1c). This suggests that a single rigid transform cannot align the rounds at single-cell scale.

### STARE: tile-based non-rigid registration with bounded memory

To register separately acquired rounds without holding a WSI in memory, we designed STARE, which aligns the DAPI channel of each moving round to the reference round in four stages (Fig. 2a; see Methods). First, STARE estimates the global rotation and translation between the two rounds on low-resolution copies of the WSI, by a rotation sweep of the normalized cross-correlation (NCC). We call this rigid transform the anchor. Second, STARE divides the reference round into tiles and processes each tile as an independent task. Within the tile, the task measures the local shift of the moving round at points spaced 64 px apart. We call these points and each measured shift a displacement vector. Third, STARE pools the displacement vectors of all tiles, removes a global affine component and smooths the remainder into one lattice-wide field by robust penalized least squares. Fourth, STARE turns the smoothed lattice into a continuous displacement field that assigns a shift to every pixel and resamples every channel of the moving round through it. Tiles serve only to measure displacement vectors, so the registered image carries no tile stitching artifacts (Fig. 2b). Its parameters are listed in Supplementary Table 1.

**Fig. 2.**
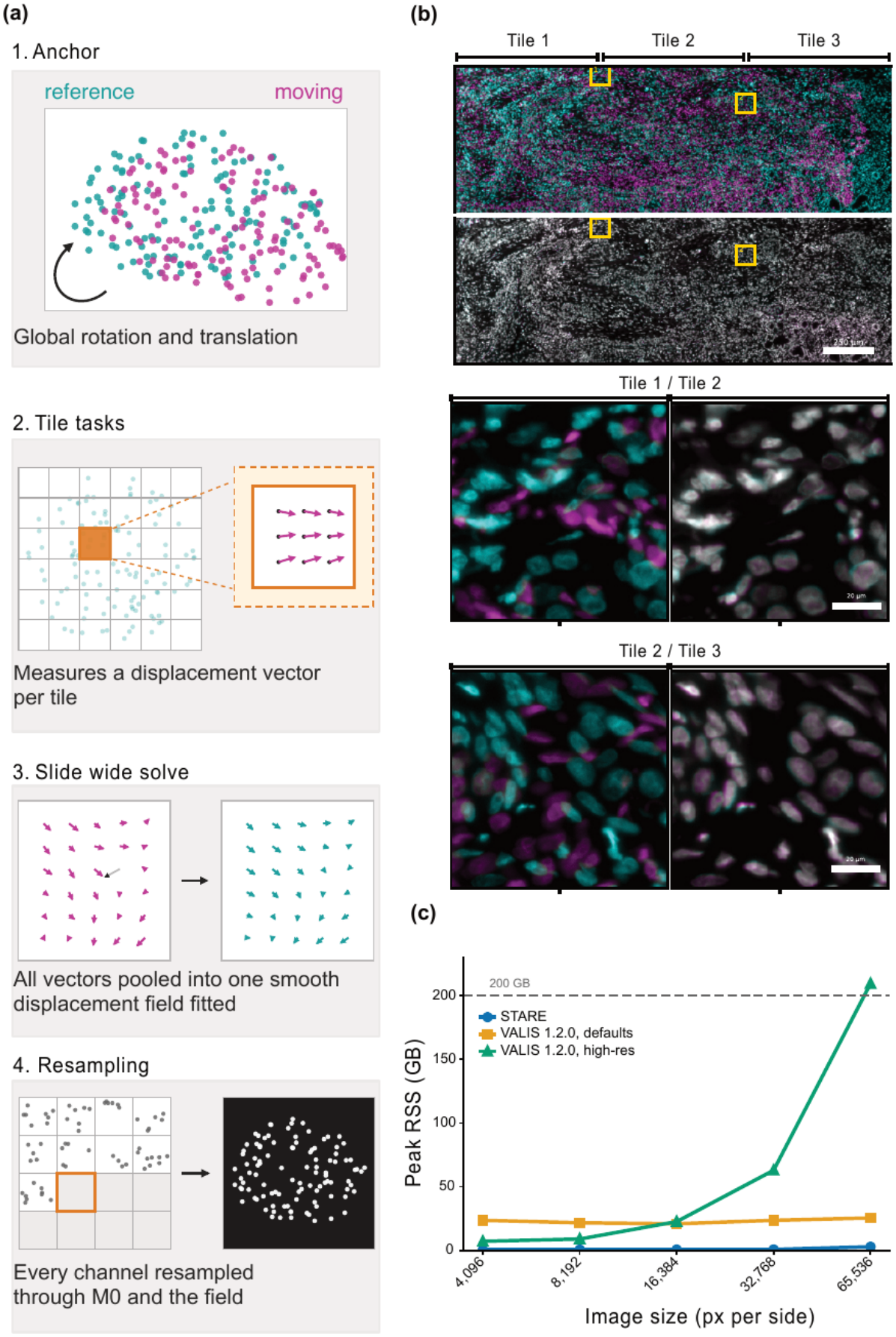
STARE, tile-bounded non-rigid registration. a, Schematic of the four stages. A rigid anchor aligns the whole moving round to the reference; tile tasks each measure displacement vectors inside one tile; one slide-wide solve pools all vectors into a single smooth displacement field; every channel is resampled through the anchor and the field, one output tile at a time. b, Two-color DAPI overlay (reference, cyan; moving, magenta) and the registered output (gray) across three adjacent tiles after STARE, with enlargements at the two tile boundaries (yellow boxes). Nuclei of the two rounds coincide and no seam is visible at the boundaries. Scale bars, 250 µm (overview) and 20 µm (enlargements). c, Peak RSS against slide size on synthetic slides of 4,096-65,536 px per side (log scales), for the largest STARE task (a tile task, or the slide-wide solve at 65,536 px), and per slide for VALIS at its default parameters (the configuration of Fig. 3) and at the high-resolution example of its documentation. Dashed line, 200 GB.

To test whether the memory of a tile task stays constant as images grow, we ran STARE and VALIS on synthetic square images of 4,096-65,536 px per side (see Methods). We report memory as the peak resident set size (RSS) of a process. On synthetic images, VALIS at its default parameters stayed at 21-25 GB between 4,096 and 65,536 px. The high-resolution setting, which adds micro-registration refinement, grew from 7 GB at 4,096 px to 209 GB at 65,536 px (Fig. 2c). The peak RSS of the largest STARE task stayed below 3 GB between 4,096 and 65,536 px (Fig. 2c, see Supplementary Note 3.2). Wall-clock scaling on synthetic images is given in Extended Data Fig. 4. These measurements indicate that the memory of a STARE tile task does not grow with image size, whereas VALIS bounds its memory only by registering downsampled images, and its memory grows with image size when it registers at higher resolution.

### STARE is more accurate than VALIS at lower memory

To compare STARE with existing methods, we registered all round pairs of the eight cohort cases with STARE, VALIS^15^ (v1.2.0), PALOM^16^, DeeperHistReg^17,18^ and ASHLAR^12^, each through its own software at a shipped parameter set, with two fluorescence settings changed by us for DeeperHistReg and with ASHLAR run on pseudo-FOVs cut from the stitched rounds (see Methods and Supplementary Note 8). All methods started from one shared preprocessing run, so differences between them arise from registration alone. ASHLAR assumes the slide stays on the stage, so it searches for each FOV only within its default maximum shift of 15 µm, whereas our re-mounted rounds are displaced by far more. We therefore ran ASHLAR as shipped, at its default maximum shift, and in addition with the moving FOVs pre-placed by the STARE rigid anchor; pre-placement did not change its Dice (see Methods, Supplementary Table 2).

To score every method with the same measure, we segmented nuclei on the unregistered image of each round, paired each nucleus of a moving round with one nucleus of the reference round, and mapped the nuclei of one round into the frame of the other through the transform that each method estimated (see Methods). We report the matched-pair nuclear Dice, computed on nuclei expanded by 10 px, and the residual centroid distance between the two nuclei of a pair.

STARE reached a matched-pair nuclear Dice of 0.84 (median over 64 round pairs; interquartile range (IQR) 0.82-0.86) against 0.80 (0.76-0.83) for VALIS (Fig. 3a,b). PALOM, DeeperHistReg and ASHLAR reached 0.80, 0.77 and 0.76, respectively, and unregistered pairs 0.51 (Fig. 3b; Extended Data Figs. 5 and 6). STARE was significantly higher than every other method (two-sided Wilcoxon signed-rank test on the 64 paired round pairs, Holm-corrected P < 0.001 for every comparison), higher in all eight cases, and in 62 of 64 round pairs against VALIS (Supplementary Table 2). Residual centroid distance also ranked STARE first, significantly lower than every other method (Holm-corrected P < 0.001): 0.63 µm (IQR 0.49-0.73) against 0.96 µm (0.83-1.28) for VALIS and 3.65 µm (3.43-3.75) unregistered, and lower than VALIS in all 64 round pairs (Fig. 3c; see Supplementary Note 6). Rigid alignment alone, the STARE anchor, gave a median Dice of 0.57 (IQR 0.52-0.66) on the same pairs, against 0.84 after the tile stage (Supplementary Table 2). This indicates that local deformation accounts for most of the cross-round misalignment that remains after a rigid transform, in line with the lower Dice of PALOM and ASHLAR, which apply one translation per block (after one slide-wide affine) or per FOV. Together, these results indicate that measuring displacement vectors tile by tile at full resolution and fitting one slide-wide field exceeds the accuracy of whole-slide non-rigid registration with VALIS without holding the image in memory.

**Fig. 3.**
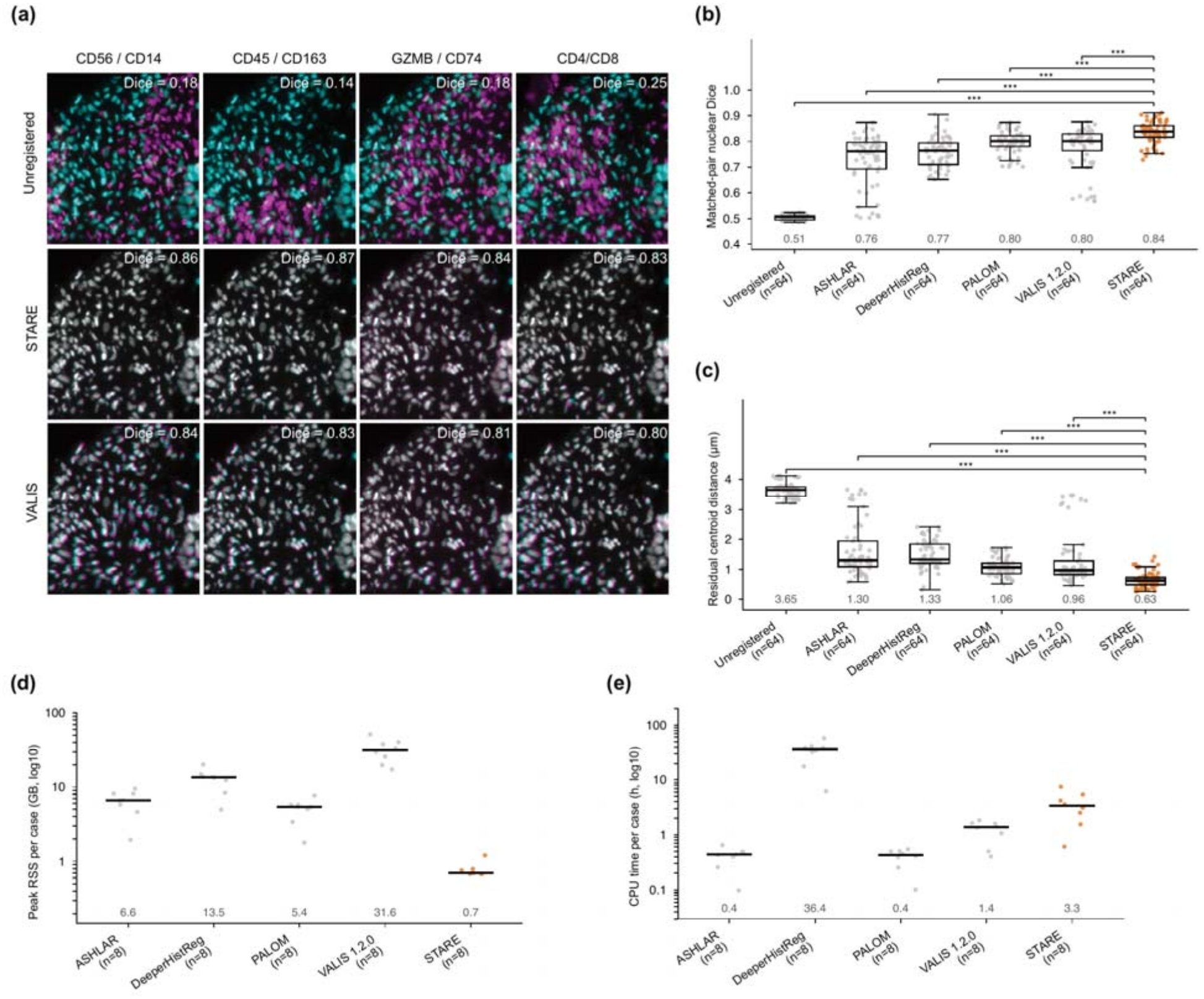
STARE is more accurate than VALIS at lower peak memory. a, Two-color DAPI overlays of one matched field (reference, cyan; moving, magenta); rows: unregistered, STARE, VALIS. b, Matched-pair nuclear Dice per method, one point per round pair (n = 64 round pairs from eight cases); center line, median; box, quartiles; whiskers, 1.5 times the interquartile range. ASHLAR as shipped. Brackets, two-sided Wilcoxon signed-rank test of STARE against each method on the 64 paired round pairs, Holm-corrected; ***P < 0.001. c, Residual centroid distance (per-pair median) of the same matched pairs per method, one point per round pair; brackets as in b. d, Peak RSS per case on the eight cohort cases at native size (n = 8 cases; one point per case, median marked): the largest registration job of the case, for STARE the slide-wide solve or a tile task; the image writer is excluded for every method. DeeperHistReg on CPU. e, CPU time per case per method on the same runs (n = 8 cases; median marked).

We next asked what this accuracy costs. We measured peak RSS and CPU time on the eight cases (see Methods). Per case, the largest STARE registration job peaked at 0.70 GB (median; range 0.68-1.20 GB) against 31.6 GB (17.2-51.4 GB) for VALIS, a 40-fold difference (Fig. 3d). STARE used more CPU time than VALIS: 3.3 CPU hours (CPU-h) per case (0.6-7.5) against 1.4 (0.4-1.8), 2.8-fold (Fig. 3e, Supplementary Table 2). PALOM and ASHLAR peaked at 5.4 and 6.6 GB and used 0.4 CPU-h each, and DeeperHistReg needed 13.5 GB and 36 CPU-h per case on CPUs (Fig. 3d,e); on a GPU, DeeperHistReg needed 3.8 GB of host memory, 0.6 CPU-h and 0.24 GPU hours (GPU-h) per case (Supplementary Table 2).

### MIRAGE embeds STARE in an end-to-end WSI pipeline

To run STARE on a cohort from raw images to single-cell tables, we embedded it in MIRAGE, a Nextflow pipeline^20^ with four subworkflows: preprocessing, registration, segmentation and postprocessing (Fig. 4a). Preprocessing reads each round through BioIO and Bio-Formats^30^, writes it as a tiled OME-TIFF with the nuclear channel first, and optionally corrects illumination with BaSiC^22^. Registration brings every round of a case onto the reference round across the whole section and at nuclear scale (Fig. 4b). Since STARE requires a nuclear counterstain shared by every round, MIRAGE keeps VALIS as a second registration mode. For segmentation, MIRAGE offers StarDist^23^, InstanSeg^24,31^ and CellSAM^25^ (Fig. 4c; Extended Data Fig. 7); all analyses reported here used StarDist. For every marker, MIRAGE quantifies the median intensity in the nucleus, the cytoplasm and the whole cell, and writes the result as a QuPath-native GeoJSON^26^ and as a SpatialData store^27^ that scverse tools^32^ read without conversion.

**Fig. 4.**
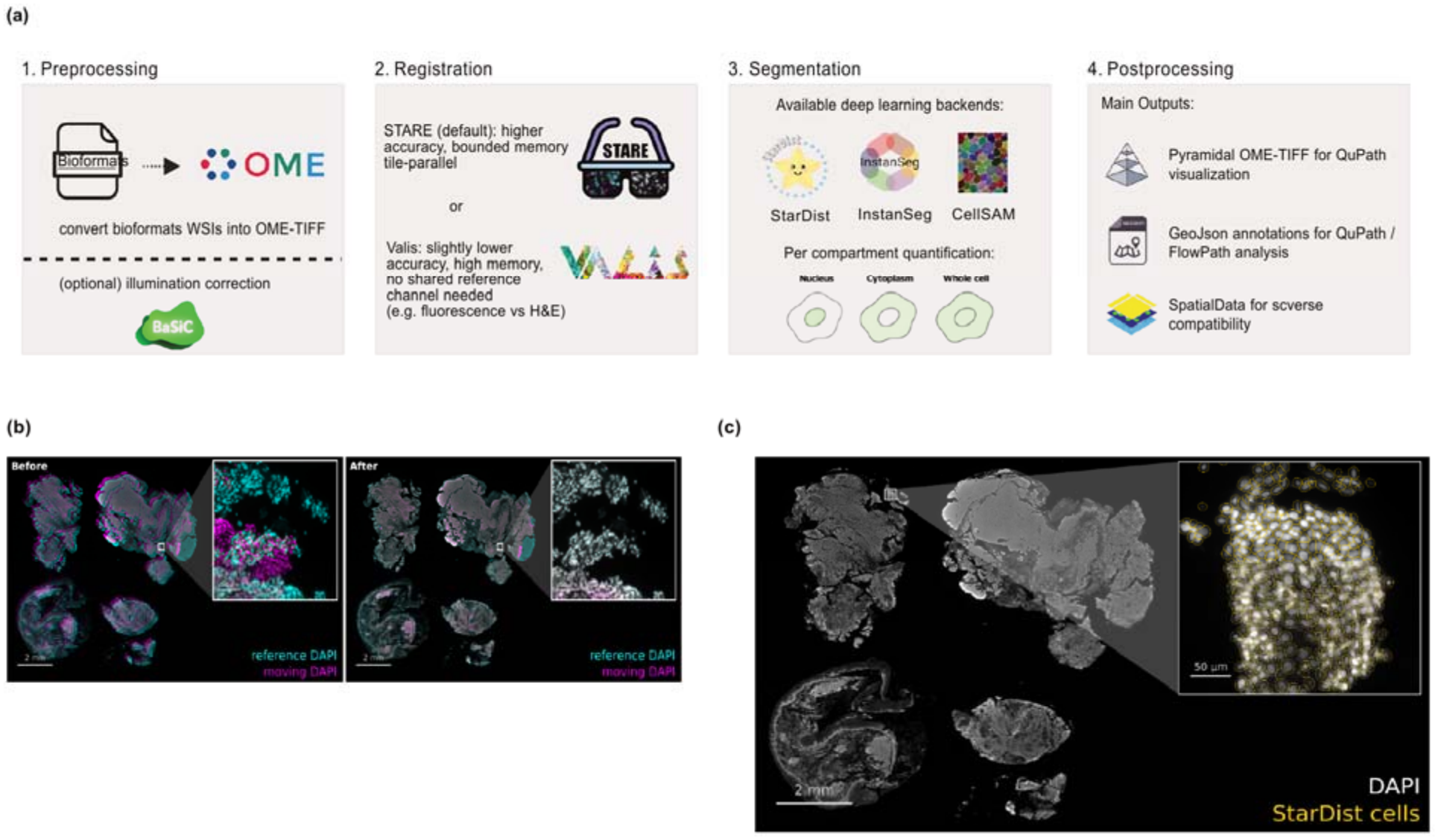
The MIRAGE pipeline. **a**, Stage graph of the four subworkflows: preprocessing (Bio-Formats conversion to OME-TIFF, optional BaSiC illumination correction), registration (STARE or VALIS), segmentation (StarDist, InstanSeg or CellSAM) and postprocessing (single-cell quantification; pyramidal OME-TIFF with QuPath GeoJSON; SpatialData store). Each process runs in a version-pinned container. **b**, Two-color DAPI overlay of a reference round (cyan) and a moving round (magenta) of one case before (left) and after (right) STARE registration, with enlarged insets. c, Registered WSI with StarDist nuclei expanded by 10 px (yellow) and an inset resolving individual nuclei (046); expansion stopped where labels collided. Scale bars, 2 mm (whole slide) and 50 µm (inset).

### FlowPath calls phenotypes by sequential hierarchical gating in QuPath

Tissue immune phenotyping requires the integration of multiple marker expression patterns to accurately identify and characterize distinct immune cell populations. A T helper cell, for instance, is CD45⁺, CD3⁺ and CD4⁺ but FOXP3⁻, and a regulatory T cell differs from it only by FOXP3. Over 18 markers, such boolean combinations are difficult to inspect by hand, so we built FlowPath, an extension for QuPath^26^. FlowPath reads the MIRAGE GeoJSON and gates cells down a declared population hierarchy (Fig. 5a). Each node applies one marker to the cells inherited from its parent, so every terminal population traces back to an ordered sequence of single-marker thresholds. FlowPath reads each marker from the nucleus, the cytoplasm or the whole cell, chosen per marker. For this study, we read every marker from the whole cell, defined as the StarDist nucleus expanded by 10 px, with expansion stopped where neighboring cells meet (see Methods). FlowPath renders cells passing a gate onto the WSI as the threshold is placed (Fig. 5b). For this panel, a CD45 gate is followed by a T and natural killer (NK) cell axis (CD3, CD8, CD4, FOXP3, CD56 and GZMB) and by a non-immune axis on CD45-negative cells (αSMA, pan-cytokeratin and vimentin). The hierarchy resolves 11 terminal populations (Fig. 5a).

**Fig. 5.**
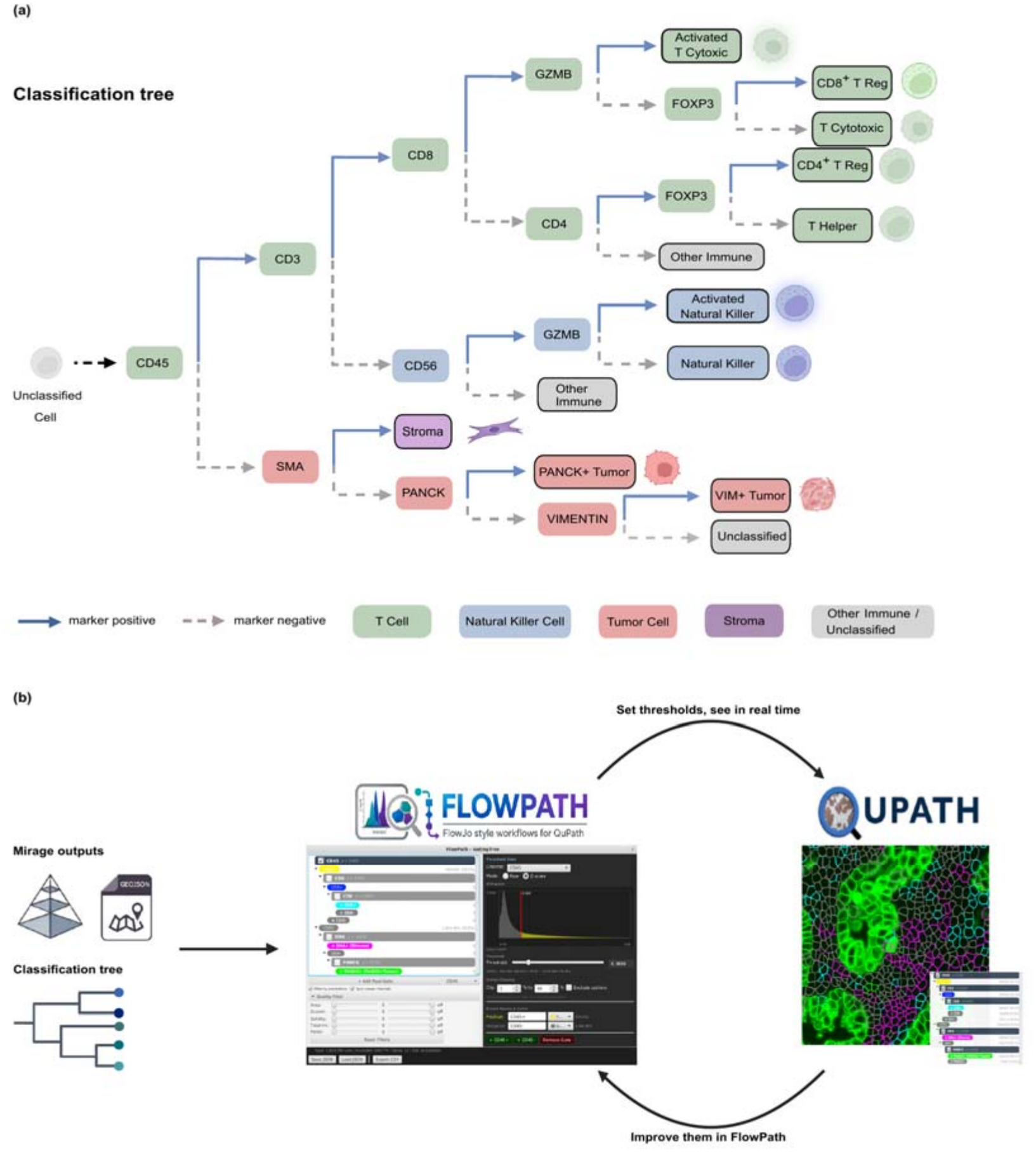
FlowPath. **a, Sequential** hierarchical phenotype tree. The classification tree declared once per panel: a CD45-only pan-immune gate, then a T/NK/lymphoid axis (CD3, CD8, CD4, FOXP3, CD56, GZMB), and a non-immune axis on the CD45-negative cells (αSMA, pan-cytokeratin, vimentin), resolving 11 terminal populations. Solid arrows, marker positive; dashed arrows, marker negative; node fill encodes the lineage of the terminal population. The two “Other Immune” leaves and the “Unclassified” leaf on the CD45-negative branch are catch-alls counted as one population: the former collect CD45-positive cells the panel cannot resolve further, the latter non-immune cells the panel does not classify. b, Interop hand-off and interactive gating. MIRAGE’s pyramidal OME-TIFF and GeoJSON, are opened in QuPath, and FlowPath gates the imported cells with the declared classification tree; a threshold set in FlowPath is rendered back onto the WSI in QuPath in real time, so it can be refined against the tissue it produces.

### Imaging-derived immune composition tracks matched RNA-seq

To test whether imaging-derived immune composition agrees with an orthogonal measurement, we selected eight laryngeal and hypopharyngeal squamous-cell carcinoma cases with RNA-seq from an adjacent section^28^, four classed as immunologically hot and four as cold by the RNA-seq-derived HOT score^33^. We registered the rounds of each case with STARE in MIRAGE and called populations with FlowPath. The CD45^+^ fraction of all segmented cells was significantly higher in hot than in cold cases (median 45% against 25%; n = 4 and 4 cases; P = 0.029, exact two-sided Mann-Whitney U test; Fig. 6a; Extended Data Fig. 8), in line with the transcriptomic classification.

**Fig. 6.**
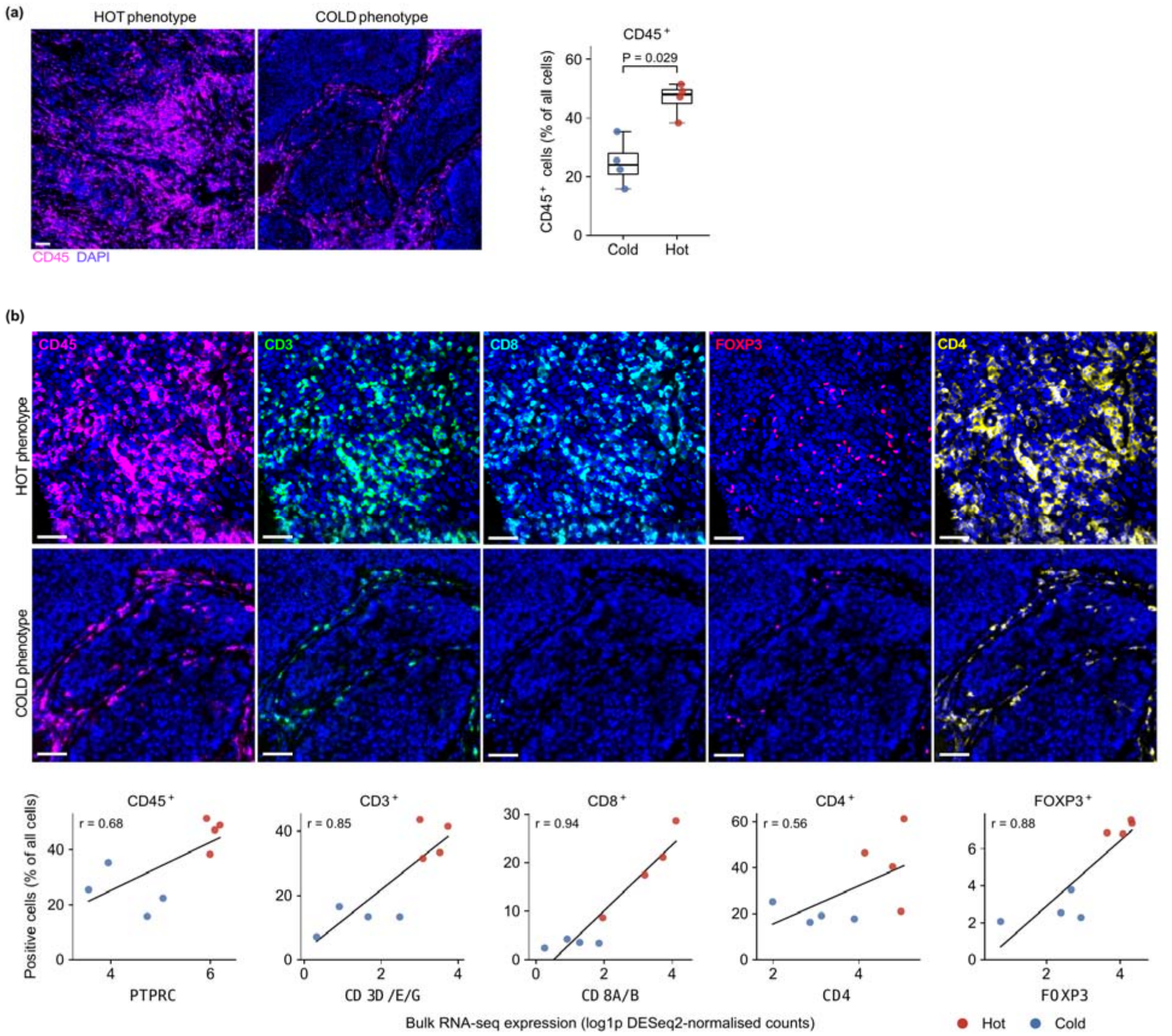
Application of MIRAGE and FlowPath to laryngeal and hypopharyngeal squamous-cell carcinoma cases. a, Left, representative images after cross-round registration, with DAPI (blue) and CD45 (magenta) for a hot and a cold case. Scale bar, 50 µm. Right, the imaging-derived immune fraction, cells called CD45-positive by FlowPath over all segmented cells, by transcriptomic category, with every case overlaid as a point (n = 4 hot and 4 cold cases) and the median marked. Cases were selected on the HOT score^33^. P, exact two-sided Mann-Whitney U test (n = 4 and 4 cases). b, Above, representative registered fields with DAPI, CD45, CD3, CD8, FOXP3 and CD4 pseudo-colored, grouped by transcriptomic phenotype. Scale bar, 50 µm. Below, per-case scatter of the bulk RNA expression of each marker gene (log1p of DESeq2-normalized counts) against the fraction of cells FlowPath called positive for the marker, for five markers. Red, hot cases; blue, cold cases. The line is an ordinary least-squares fit and r the Pearson correlation coefficient across the eight cases (n = 8); no hypothesis test is applied.

We next asked whether imaging-derived fractions agree quantitatively with bulk expression. For five markers (CD45, CD3, CD8, CD4 and FOXP3), we compared the fraction of cells that FlowPath called positive for the marker with the expression of its gene across the eight cases (see Methods). Fractions and expression were positively correlated for all five markers, including FOXP3, the rarest (Fig. 6b). Scores from MCP-counter^34^ deconvolution of the same RNA-seq data for T cells, CD8^+^ T cells, cytotoxic lymphocytes, NK cells and fibroblasts were compared with the matching imaging-derived fractions (Extended Data Fig. 9).

Thus, by registering nine rounds per case with STARE, quantifying them with MIRAGE and gating them with FlowPath, we derived immune population fractions that recapitulate the RNA-seq-derived immune content of the same tumors.

## Discussion

In this paper we presented STARE, a non-rigid registration method for separately acquired whole-slide mIF rounds whose memory is bounded by a tile window rather than by the WSI, and MIRAGE, an open-source pipeline that runs STARE from raw WSIs to an analysis-ready single-cell table, together with FlowPath, an interactive QuPath extension that turns that table into cell populations by hierarchical gating.

Bounding memory did not cost accuracy at the scale of a nucleus. Against VALIS^15^ and DeeperHistReg, the two benchmarked methods that estimate a non-rigid displacement field across the WSI, STARE reached a significantly higher matched-pair nuclear Dice and a lower residual centroid distance in every case. Its peak memory was about 40-fold lower than that of VALIS, at about 2.8-fold more CPU time (medians of the per-case ratios; Fig. 3b-e). STARE was also more accurate than PALOM and ASHLAR, which apply one translation per block or per FOV.

Both the wet-lab protocol and the software are designed to run without specialized infrastructure. Because alignment is solved in software rather than in the instrument, the assay runs on a conventional wide-field microscope or scanner with standard antibody panels. The two markers per round used here reflect our configuration, not an intrinsic limit: our rounds used mouse- and rabbit-raised primaries detected with AlexaFluor647 and AlexaFluor790 secondaries, chosen for spectral regions with low tissue autofluorescence. Primaries raised in further species, isotype-specific secondaries or directly conjugated primaries would allow up to four markers per round, as reported for sequential immunostaining^8^. We have performed 9 rounds on a single section, which indicates that tissue integrity and antigen detectability withstand repeated stripping and re-staining at this depth. At four markers per round, nine rounds would profile 36 markers. Staining and stripping run in parallel on up to ten sections, and overnight automated scanning roughly halves hands-on acquisition time, so we estimate 36-marker profiles for ten samples in approximately one month, with throughput set by tissue size and imaging capacity.

On the computational side, each MIRAGE module runs in its own version-pinned container, so the same workflow runs from a laptop to a high-performance computing cluster. With STARE, registration of one case took a median of 11 min of wall-clock time (2-32 min) when its tile tasks and round pairs ran in parallel on a cluster (100 CPUs), and 1.5 h (0.2-4.9 h) with round pairs run one after another, against 33 min (10-46 min) for VALIS in one 4-CPU process. No STARE task needed a GPU or more than 2.4 GB of memory.

MIRAGE keeps VALIS as a second registration mode. Its GeoJSON output plugs into existing QuPath workflows, where FlowPath identifies cell types by hierarchical gating, and its SpatialData store^27^ makes the same quantification available to scverse tools without conversion.

Beyond the iterative staining protocol used here, STARE applies to any cyclic imaging approach that acquires a shared reference channel in every round, including t-CyCIF^9^, IBEX^10^ and sequential chromogenic mIHC^35^.

In summary, by combining iterative staining with tile-bounded non-rigid registration, we show that 18-marker whole-slide mIF can be acquired on a conventional microscope or scanner and registered on commodity CPUs at the accuracy of whole-slide non-rigid registration and around 40-fold lower peak memory. In eight laryngeal and hypopharyngeal squamous-cell carcinomas, immune fractions from MIRAGE and FlowPath recapitulated marker-gene expression in matched RNA-seq, providing an open-source route from raw multiplexed WSIs to single-cell immune profiles at a memory per task that does not grow with slide size.

## Methods

### Tissue samples

Formalin-fixed paraffin-embedded (FFPE) tissue was selected from the laryngeal and hypopharyngeal squamous-cell carcinoma cohort previously analyzed in the PRESERVE project^28^. Eight cases were chosen on their transcriptomic immune profile: four with a high HOT score^33^ (immunologically hot; 046, 052, 36766 and 5456) and four with a low HOT score (cold; 10338, 15370, 15897 and 24086).

### Iterative immunofluorescence staining and stripping

The staining protocol was adapted from published iterative immunofluorescence methods^8,29^. Sections were deparaffinized in xylene (Sigma-Aldrich; two immersions of 10 min at room temperature (RT)) and rehydrated through 100%, 95%, 80% and 70% ethanol in distilled water (PanReac AppliChem; 5 min each). Slides were pretreated in 0.5% SDS in 62.5 mM Tris-HCl pH 6.8 with 0.8% β-mercaptoethanol (both Sigma-Aldrich; added immediately before use) at 95 °C for 10 min. Antigens were retrieved in boiling 1 mM EDTA (Thermo Fisher Scientific) in 8 mM Tris-HCl pH 8 for 30 min, and slides were cooled to RT for 30 min. After three 5-min washes in PBS (Microgem), sections were permeabilized with 0.5% Triton X-100 (Sigma-Aldrich) in PBS for 30 min at RT.

After two further PBS washes, autofluorescence was quenched in freshly prepared 4.5% H₂O₂ and 24 mM NaOH in PBS (Sigma-Aldrich) under an LED lamp (Niello, L-QB1) positioned ∼15 cm above the slide for 1 h at RT (Extended Data Fig. 2), followed by three 5-min PBS washes. Sections were blocked with 300-400 µL per slide of 14.6 mg/mL maleimide (Sigma-Aldrich) and 5% normal donkey serum (Jackson ImmunoResearch) in PBS for 1 h at RT in a humidified chamber. Moreover, sections were pre-incubated for 1 h with secondary antibodies alone, diluted in antibody buffer.

Primary antibodies were diluted in antibody buffer (Tris-buffered washing buffer with donkey serum, NaN₃ and trehalose; compositions in Supplementary Note 1) and incubated overnight at 4 °C or for 2 h at RT in a humidified chamber. After three 10-min washes in washing buffer, AF647 donkey anti-mouse (Thermo Fisher Scientific, A32787) and AF790 donkey anti-rabbit (Jackson ImmunoResearch, 711-655-152) or AF750 goat anti-rabbit (Thermo Fisher Scientific, A-21039) secondary antibodies were applied for 1 h at RT at 1:400 dilution, followed by three further washes. Nuclei were counterstained with 0.5 µg/mL DAPI (Sigma-Aldrich) in PBS for 30 min. After a brief PBS rinse, slides were mounted in 70% glycerol with 1.5% DABCO (Sigma-Aldrich) in PBS. In each round, one mouse and one rabbit primary antibody were applied. Suppliers, catalog numbers, RRIDs and working dilutions (1:20-1:1,000) of all 18 primary antibodies are listed in the Supplementary reagents table (see Supplementary Note 1).

After imaging, coverslips were detached by standing slides vertically in PBS for 30 min with gentle agitation, and residual mounting medium was removed by two PBS washes. Antibodies were stripped in 1% SDS in 31.25 mM Tris-HCl pH 6.8 with 20 mM dithiothreitol (Thermo Fisher Scientific; added immediately before use), pre-heated to 65 °C, for 30 min with gentle mixing. Slides were then washed for at least 30 min in washing buffer replaced every 10 min. Permeabilization and blocking were omitted in later rounds. Staining, imaging and stripping were repeated for up to 9 rounds per slide. In the cohort, the 18 markers of the panel were acquired in nine rounds in the order αSMA/panCK, CD163/CD45, CD8/CD4, FOXP3/VIM, CD14/CD56, p53/CD3, ARID1A/PD-L1, L1CAM/PD-1 and CD74/GZMB (Extended Data Fig. 1).

Stripping efficiency was verified on two validation sections. After each stripping step, these sections were incubated with secondary antibodies only, counterstained with DAPI and imaged before the next round (Extended Data Fig. 3). Slides not processed within 3 days were stored at −20 °C in glycerol-sucrose storage buffer. Slides were preferably stored unstripped after the last staining round, because the subsequent stripping step reduced autofluorescence or background accumulated during storage.

### Image acquisition

Images were acquired on a fully motorized Nikon Eclipse Ti2 wide-field microscope with a CFI Plan Apo λD 20×/0.80 NA DIC N2 objective (OFN25, working distance 0.8 mm; Nikon Europe). DAPI, AF647 and AF790 or AF750 were excited by the 405, 640 and 740 nm laser lines of a Celesta illuminator (Lumencor). Emission passed a multiband dichroic mirror (MXR00543, Semrock) and single-band filters of 438/24 nm (DAPI), 685/40 nm (AF647) and 819/44 nm (AF790 or AF750), and was recorded on a Kinetix sCMOS camera (Teledyne). Laser power and exposure time were constant across samples. WSIs were acquired with the Large Image function of NIS-Elements 6.10.03 (Nikon) as 2,048 × 2,048 px FOVs with 10% overlap, with the software’s automatic shading correction and image registration. The pixel size was 0.325 µm.

### MIRAGE implementation

MIRAGE was implemented in Nextflow DSL2^20^ (Nextflow ≥25.04.0; pipeline manifest 1.0.0) as four subworkflows: preprocessing, registration, segmentation and postprocessing. Work was dispatched per patient, and within a patient per round and per marker channel. Every process ran in its own version-pinned container. First-party images were built from Dockerfiles in the repository and published on Docker Hub. STARE and VALIS ran in first-party images; the VALIS image (bolt3x/mirage-valis:1.0.0) is the digest-pinned upstream cdgatenbee/valis-wsi:1.2.0 with four changes that let a non-root user run it under Apptainer and no Python package added. The illumination-correction process ran an unmodified third-party image.

Memory and wall-clock requests were fixed per process or derived from a window parameter or from input size, and increased with the attempt number on retry; CPU requests were fixed. In the STARE mode, tasks requested 1 to 4 CPUs; the anchor and the slide-wide solve requested 2 GB, and each tile task and each resampling task 4 GB, independent of slide size. In the VALIS mode, registration requested 8 CPUs and 64 GB, doubling on each of at most three retries up to 512 GB. Requests for the other processes and the retry rules are given in Supplementary Note 2. The pipeline ran under Docker or Singularity/Apptainer and was developed and tested on Linux with SLURM. The cohort was registered with STARE (registration_method = tiled), the shipped default of the pipeline; VALIS (registration_method = valis) is retained as an alternative registrar.

### Image conversion and illumination correction

Each round was read with BioIO (bioio 3.5.0; through Bio-Formats^30^ for formats without a native BioIO reader) and written as an uncompressed, tiled BigTIFF OME-TIFF with one page per channel and 2,048 px storage blocks. The nuclear channel (DAPI) was moved to channel index 0. Illumination was corrected with BaSiC^22^ through the nf-core basicpy module (image 1.2.0-patch5, digest-pinned). The WSI was partitioned into a regular grid of ceil(W/1,950) × ceil(H/1,950) non-overlapping pseudo-FOVs of at most 1,950 px, differing by at most 1 px, and the flatfield was fitted with the module defaults. Darkfield estimation was off, so each pseudo-FOV was divided by the flatfield and no additive offset was removed; the nuclear channel was not corrected. Illumination correction was skipped for the cohort analyzed here.

### Registration with VALIS

In the pipeline’s VALIS mode, valis-wsi 1.2.0^15^ (container bolt3x/mirage-valis:1.0.0, built on the digest-pinned cdgatenbee/valis-wsi:1.2.0) registers all rounds of a patient in one run, aligning the rounds serially toward the reference round on the nuclear channel (Supplementary Table 3). It runs register() with the default parameters of valis-wsi 1.2.0, the configuration benchmarked here, with the registration channel passed by index (the nuclear channel, index 0) instead of found by VALIS from the channel name; a second option (reg_valis_mode = hires) runs the high-resolution example of the VALIS documentation. Rounds are warped at full resolution with bicubic interpolation and cropped to the reference frame.

### STARE

STARE registered each moving round to the reference round in four stages, run as independent tasks. The parameters given below are the stare-registration defaults, used throughout this study. STARE was run as the stare-registration package, version 1.3.0 (github.com/sceriff0/stare; container bolt3x/mirage-stare:1.0.0).

For the global rigid anchor M0, both nuclear channels were read in row bands and reduced by one common integer factor to thumbnails whose longest side was at most 1,024 px. Intensities were rescaled over the 1st-99.9th percentile window, blurred with a Gaussian of σ = 1 px, and set to zero outside an Otsu tissue mask^36^. At 256 px, the moving thumbnail was rotated over 360° in 3° steps, and each angle was scored by the NCC peak. The two best distinct angles were refined on the full thumbnail over ±3° in 1° steps and then over ±0.75° in 0.25° steps, and translation was estimated to sub-pixel precision by tenfold upsampled cross-correlation. M0 was accepted when its correlation peak was at least 0.3 and at least 1.15 times that of the runner-up. Otherwise, a rigid transform was fitted to oriented FAST and rotated BRIEF (ORB) keypoint matches^37^ on the thumbnails by random sample consensus (RANSAC) and accepted with at least 30 inliers; if neither passed, the candidate transforms were compared on up to eight 1,024 px nuclear patches read at full resolution, a candidate confirmed by at least three patches was used, and otherwise the best candidate was kept and flagged as unverified. The translation was rescaled to full resolution by the reduction factor.

For local measurement, the reference frame was divided into a regular grid of tile cores of 2,048 px, one tile task per tile. Displacements were measured on a slide-wide lattice with a node every 64 px (the stride) and correlation windows of 128 px, so that each lattice node belonged to exactly one tile. Each tile task decoded its core plus a read margin of three strides (192 px) on each side of the reference nuclear channel. This 2,432 px square (5.9 megapixels) is referred to below as the read window. The corresponding region of the moving round was decoded and warped through M0 into the read window. Correlation windows with less than 25% tissue coverage were skipped. A first pass at quarter resolution captured displacements of up to one stride and pre-warped the moving crop. A second pass at full resolution subtracted a Gaussian blur of σ = 3 px from both crops, applied a Hann window, cross-correlated them in the Fourier domain and located the peak by a three-point Gaussian fit.

Together, the two passes measured residual displacement after M0 of up to about two strides per axis (±128 px, ∼±42 µm). A displacement vector was kept when its peak was at least 1.2 times the next local maximum. Each tile task returned its displacement vectors, their peak ratios and their median, recorded as the local error estimate of the tile. The normalized correlation error and the Otsu foreground fraction of each crop were also returned. They were recorded for diagnosis and not used for acceptance.

The slide-wide solve was run once per WSI on the pooled displacement vectors. It held one displacement vector per lattice node, so its memory grew with slide area. Displacement vectors were accepted when finite and shorter than the range gate (reg_tiled_max_disp, which defaults to reg_tiled_halo; 256 px). The range gate was not binding, because the two-pass correlator measured at most about two strides (128 px) beyond the anchor. Small residuals were kept as measurements rather than set to zero.

An affine transform fitted by Huber-weighted least squares was subtracted first, so that a rotation left by M0 was not penalized as roughness. The residual was smoothed by robust penalized least squares solved with the discrete cosine transform (DCT-PLS)^21^, with bisquare weights. The smoothing parameter was selected once per slide by spatial block cross-validation, with a buffer ring around held-out blocks when residuals were spatially correlated. Each displacement vector was assigned an uncertainty from the held-out residuals, binned by peak ratio, and the fit was repeated with inverse-variance weights at the same smoothing parameter. With fewer than 25 displacement vectors the smoothing was selected by generalized cross-validation, with fewer than six only the affine was fitted, with one or two a single median translation, and with none the transform reduced to M0.

For resampling, the lattice was re-indexed to the moving frame and interpolated by a cubic B-spline into one continuous displacement field over the WSI, held constant outside the outermost lattice nodes. Every channel of the moving round was resampled through M0 composed with the displacement field, with the inverse mapping solved by fixed-point iteration to 0.001 px (at most 50 iterations). Interpolation was bilinear; output values were clipped at zero, rounded half-to-even and clamped to the source data type. Output was streamed one output tile at a time to an uncompressed tiled OME-BigTIFF with 1,024 px storage blocks. Every output tile sampled the same continuous displacement field, so the output carried no tile seams and required no blending.

### Segmentation

Segmentation was run on the registered reference-frame image and produced two instance-label masks per patient, for nuclei and whole cells. For the cohort, StarDist^23^ was run on the nuclear channel with a custom model, specified by segmentation_model as a Hugging Face reference pinned to one commit (https://huggingface.co/DSUnit/stardist, commit 68b9440; the pipeline default) and cached in segmentation_model_dir for offline use, CSBDeep percentile normalization between 1.0 and 99.8, a 16 × 16 tile grid and the model’s own probability and non-maximum-suppression thresholds (0.61 and 0.3; model training in Supplementary Note 4). Whole-cell masks were obtained by expanding each nucleus by 10 px, with expansion stopped where labels collided. InstanSeg^24,31^ was run with the fluorescence_nuclei_and_cells model on the full multichannel image at the physical pixel size of the slide, in 512 px tiles with a batch size of 16, and returned both masks. CellSAM^25^ was run on the nuclear channel with a bounding-box threshold of 0.4 in 1,024 px blocks with 56 px overlap, and whole-cell masks were derived by the same 10 px expansion (Extended Data Fig. 7).

### Single-cell quantification and export

Marker intensities were measured per cell, one task per marker, in three compartments: the whole cell, the nucleus (the cell intersected with the nuclear mask) and the cytoplasm (cell minus nucleus). Cells that did not overlap the nuclear mask were given missing nuclear values and whole-cell cytoplasmic values. By default, the median intensity of every marker in each compartment was reported, together with the whole-cell mean, written as a bare column named by the marker. The expanded option added the mean and integrated intensity per compartment. All other columns followed the grammar "marker: compartment: statistic", with compartment in {Nucleus, Cytoplasm, Cell} and statistic in {Median, Mean, Sum}. Area, perimeter, eccentricity, solidity, convex area and major and minor axis length were written once per cell (Supplementary Table 4).

Quantified cells were written in two formats alongside the registered image. A QuPath-native GeoJSON paired each whole-cell polygon (simplification tolerance 1.0 px, two decimal places) with its measurements and carried the nuclear polygon as nucleusGeometry. A second GeoJSON without nucleusGeometry was written for faster loading. A companion CSV held raw values with z-scores computed column-wise across all cells of the patient. A SpatialData store^27^ in Zarr format held the cell and nuclear label images, the polygon sets and an AnnData table with pixel centroids and a z-score layer, in pixel and micrometer coordinate systems; the image was not embedded. The store is readable by scverse tools^32^ without conversion. The registered image is written as a pyramidal OME-TIFF with 512 px storage blocks, up to eight levels at a scale factor of 2 and zstd compression.

#### FlowPath

FlowPath was implemented as an extension for QuPath 0.7.0^26^ and released under the MIT license. It gates the cells that QuPath imports from the MIRAGE GeoJSON down a declared population hierarchy, in which each node applies one gate to the cells inherited from its parent. Five gate types are available: one-dimensional threshold, quadrant, polygon, rectangle and ellipse. Every gate axis reads its marker from the nuclear, cytoplasmic or whole-cell compartment and from any statistic the export carries, chosen per axis. A one-dimensional gate is stored as a threshold on the measurement as exported, and a cell is positive at or above the value; a quadrant gate holds one threshold per axis, and a shape gate assigns a cell by whether its value pair lies inside the shape, boundary included. A saved hierarchy (flowpath.json) stores every gate and can be reopened on another slide (see Supplementary Note 5).

For this study, only one-dimensional gates on whole-cell median intensities were used (Supplementary Table 4). CD45 was gated first. CD45^+^ cells were gated on CD3; CD3^+^ cells on CD8 and then CD4, with FOXP3 and GZMB below them; CD3^−^ cells on CD56 and then GZMB; and CD45^−^ cells on αSMA, pan-cytokeratin and vimentin, giving 11 terminal populations (Fig. 5a). The fractions reported in Fig. 6 are marker-positive fractions: cells at or above the threshold of one marker, judged independently of the hierarchy, over all segmented cells inside the tissue annotation of the case. They are not the terminal populations of the hierarchy, so, for example, CD4^+^ cells include CD4^+^ cells outside the T-cell branch. FlowPath gating was not compared with an independent annotation.

### Registration-accuracy benchmark

All methods were run on the same converted rounds, so differences between them arose from registration alone (Supplementary Table 2). The unit of comparison was the round pair, each moving round scored against the reference round of the same case (n = 64 pairs from eight cases, the eight moving rounds of the nine-round protocol in each; two further stains outside the protocol were registered with the others but not scored, see Supplementary Note 6). The rows reported in Fig. 3 were: STARE 1.3.0 with its default parameters; VALIS 1.2.0 with its default parameters, scored after register() (see Supplementary Note 6); PALOM 2026.4.1 with its documented recipe; DeeperHistReg 1.0.1 at its shipped high-resolution preset with the fluorescence setting on CPU, scored on the image its writer draws; and ASHLAR 1.20.0 as shipped, at its default maximum shift of 15 µm; the run with its moving pseudo-FOVs placed by the STARE rigid anchor M0 is reported as "ASHLAR (anchored)" in Supplementary Table 2. All are reported in Supplementary Table 2. The unregistered condition was the moving round in its native frame.

Nuclei were segmented with the production StarDist model on each round’s own native image, so segmentation did not depend on any registered output. The nuclear polygons of one round were mapped into the frame of the other through the transform each method estimated, in the direction the method defines it (moving to reference for STARE and ASHLAR, reference to moving for VALIS, PALOM and DeeperHistReg).

Nuclei were paired after every transform of every method, by linear sum assignment within each connected component of the candidate graph, maximizing the number of pairs and then minimizing total centroid distance, with mutual nearest-neighbor pairing in any connected component of more than 5,000 cells. A pair was admissible when its centroids lay within 1.5 times the median equivalent radius of the outlines scored (the expanded outlines for the primary metric), pooled over the two rounds. The matched fraction was 0.93-0.94 for each of the five methods of Fig. 3 and is given per method in Supplementary Table 2.

The primary metric was the matched-pair nuclear Dice coefficient, D = 2 Σ□ |X□ ∩ Y□ | / Σ (|X□ | + |Y□ |), where X□ and Y□ are the two outlines of the i-th matched pair, |X□ | and |Y□ | their polygon areas, |X ∩ Y□ | is derived from the intersection over union of the two outlines rasterized in their bounding-box window at twofold supersampling, and sums run over all matched pairs whose bounding-box window does not exceed 4 × 10 supersampled pixels. The masks were the StarDist nuclei expanded by 10 px, the cell outlines quantified for the cohort; Dice on the bare nuclear masks is given in Supplementary Note 6. The second metric was the residual centroid distance, the distance between the centroids of the two outlines of a matched pair after registration, summarized per round pair as its median (Fig. 3c) and 90th percentile (Supplementary Table 2).

### Benchmarked methods (ASHLAR, PALOM, DeeperHistReg)

Each external method was run through its own entry point with a shipped parameter set, its own reader and writer, on the nuclear channel, and was scored with the transform it estimated (see Supplementary Note 8). ASHLAR 1.20.0^12^ requires unstitched microscope FOVs. Every WSI of a case was therefore cut on one grid of pseudo-FOVs of 1,950 px at a pitch of 1,755 px (10% overlap), in whole pixels and without stage error, with edge pseudo-FOVs zero-padded. Gaussian noise (s.d. 0.2% of each channel’s 1st-99th percentile range, at least 3 counts) was added to reference pseudo-FOVs to prevent failures of the error metric on identical overlaps. ASHLAR was run once per case through its unmodified command at its default maximum shift of 15 µm. The rounds of one case were displaced by ∼386 µm from one another, approximately 26-fold the default maximum shift, and ASHLAR replaces the position of a pseudo-FOV displaced beyond the maximum shift by the prediction of its linear stage model. ASHLAR first estimates one coarse offset between cycles, which absorbs most of this displacement. At its default setting it reached a median Dice of 0.76 (IQR 0.69-0.80), and the same Dice with the moving pseudo-FOVs placed by the STARE rigid anchor M0 before it ran.

PALOM 2026.4.1^16^ was run on CPU. A six-parameter affine transform was estimated from 4,000 ORB keypoints matched between ∼2,000 px thumbnails, then refined by one whole-pixel shift per 2,048 px reference storage block (666 µm at 0.325 µm/px), from cross-correlation of Laplacian-filtered blocks (upsample = 1, σ = 0, the Aligner defaults). Shift lengths were thresholded, and a linear trend was fitted over the block grid to the shifts below the threshold. Shifts disagreeing with the trend, and those of blank blocks, were replaced by the trend value. Each moving block was resampled bilinearly through the affine composed with its shift onto the reference grid. PALOM continues with the identity transform when keypoint matching fails. Such runs were reported as they were.

DeeperHistReg 1.0.1^18^, which implements RegWSI^17^, was run with its default_initial_nonrigid_high_resolution preset. WSIs were loaded at one-fifth of full resolution and resampled to a short side of at most 8,192 px (1.6 µm per working pixel on the cohort slides, where the cap did not bind), normalized to [0, 1] and equalized by contrast-limited adaptive histogram equalization (CLAHE). For the initial alignment, keypoints were matched by pretrained deep keypoint detection and matching and by scale-invariant feature transform (SIFT) keypoints and RANSAC at nine sizes and at rotations of the moving image in 60° steps, and the candidate with the most matches was kept as a four-parameter similarity transform. Instance optimization of a dense displacement field ran over a nine-level Gaussian pyramid for 1,100 Adam iterations, maximizing local NCC (7 px window) with a diffusion regulariser. The field was upsampled linearly to full resolution and applied to every channel. The reported row ran on CPU with the fluorescence setting.

### Computational-performance measurement

Registration cost was measured on the eight cohort cases at native size (Fig. 3d,e). Every method, VALIS included, was run through the benchmark harness, which recorded for every job the wall-clock time, CPU time and peak RSS. STARE stage jobs had 2 CPUs (anchor, tile tasks), 1 (solve) or 4 (resampling); every other method ran as one 4-CPU job per round pair (PALOM, DeeperHistReg) or per case (VALIS, ASHLAR). CPU time was read from the operating system (rusage for the STARE stage jobs; the cgroup counter of the job, or rusage where none was available, for the other methods). Peak RSS was read by wait4 for the STARE stage jobs (ru_maxrss, the high-water mark of the largest single process) and by sampling the summed resident set of the process tree every 0.2 s for the other methods; the two instruments differ (see Supplementary Note 7). Memory for the anchor, tile and solve jobs of STARE was requested as in the pipeline (2, 4 and 1 GB, multiplied by the attempt number); every other job was requested on a ladder of 16, 64, 256, 512 and 700 GB, starting at 256 GB for VALIS and at 16 GB otherwise; a job killed for memory was rerun one rung up, a job lost to the node, out of time or killed by a signal was rerun once at the same rung (with twice the time limit after a timeout), and every attempt was recorded (10 of the 78 DeeperHistReg pair jobs, extra stains included, and one ASHLAR case were rerun at 64 GB; no STARE, VALIS or PALOM job was rerun). Per case, peak RSS was the maximum over the registration jobs of that case, with the image writer excluded for every method (for STARE, the largest job was the slide-wide solve or a tile task; its resampling job, which writes the image, peaked at 0.6-2.4 GB), CPU time was the sum over jobs, and wall-clock time was reported both as the sum over jobs (sequential) and as the longest job (all tile tasks in parallel). Failed attempts are reported with their CPU time in Supplementary Table 2. Memory against image size (Fig. 2c) was characterized on a synthetic matrix of image sizes of 4,096, 8,192, 16,384, 32,768 and 65,536 px with 11 rounds per synthetic patient (one reference and ten moving), each of 3 channels, with VALIS run at its default parameters and at the high-resolution example of its documentation. Synthetic images carried a nuclear texture quilted from one cohort slide, with tissue covering half of each image; each moving round was rotated by up to ±1°, translated by up to ±2% of the side and deformed by up to 5 µm, the same in micrometers at every size (see Supplementary Note 7). Each size was run once. Experiments were run on a Slurm-managed (v24.11.5) cluster running Rocky Linux 9.5. GPU jobs ran on a node with 8 × NVIDIA H200 GPUs, 2 × AMD EPYC 9454 CPUs (96 cores) and 1.5 TB RAM. CPU jobs ran on nodes with 2 × AMD EPYC 9654 CPUs (192 cores) and 768 GB RAM.

### RNA-seq, HOT score and deconvolution

Bulk RNA-seq was obtained from a tissue section adjacent to the imaged section of each case, as described previously^28^. The HOT score was computed as described by Foy et al.^33^. Counts were normalized with DESeq2 and log1p-transformed. For each population, the imaging-derived fraction was compared with the normalized expression of its defining gene or genes: PTPRC for CD45^+^, the sum of CD3D, CD3E and CD3G for CD3^+^, the sum of CD8A and CD8B for CD8^+^, CD4 for CD4^+^ and FOXP3 for FOXP3^+^ cells, with gene counts summed before the log1p transform. Agreement was summarized by an ordinary least-squares fit and the Pearson correlation coefficient across the eight cases, without a hypothesis test. Immune and stromal cell abundance scores were also estimated with MCP-counter^34^ (arbitrary units, comparable across samples for one cell type) and compared with the imaging-derived fractions of the matching populations as paired points, summarized by Spearman’s ρ, without a fitted line or hypothesis test (Extended Data Fig. 9).

### Statistics and reproducibility

For the immune analyses, the unit of replication was the case (n = 8; four hot and four cold by HOT score). Registration metrics were computed over the 64 round pairs of the eight cases (eight per case) and over all matched nuclei within each pair. Matched-pair nuclear Dice and residual centroid distance were compared between STARE and each other method by a two-sided Wilcoxon signed-rank test on the 64 paired values, with Holm correction over the five comparisons for each metric. Because the round pairs of a case come from one section, the test was repeated on the eight per-case medians of the paired differences by an exact Wilcoxon signed-rank test (see Supplementary Note 6); the median paired difference with its IQR and the number of pairs in which STARE was higher (Dice) or lower (centroid distance) were reported alongside. In box plots, the center line marks the median, box limits the upper and lower quartiles, whiskers extend to the most extreme value within 1.5 times the IQR of the box, and all observations are overlaid as points. In Fig. 6a, the CD45^+^ fraction of hot and cold cases was compared by an exact two-sided Mann-Whitney U test (n = 4 and 4; the smallest attainable P is 0.029). The fraction-versus-expression analyses were descriptive, and no hypothesis test was applied to them. Sample size was not predetermined. Randomization and blinding were not applicable to this computational benchmark. StarDist 0.9.1 (on TensorFlow 2.15.0), InstanSeg (instanseg-torch 0.1.1) and CellSAM (commit 362a8e5), the latter two on PyTorch 2.6.0, ran in the containers described above; all other versions are given above.

### Use of large language models

A large language model (Claude, Anthropic) was used to assist with editing the manuscript text. All text and code were reviewed and verified by the authors, and no model output was used as data or results.

### Reporting summary

Further information on research design is available in the Nature Portfolio Reporting Summary linked to this article.

### Data availability

The data underlying this article will be shared on reasonable request to the corresponding author.

### Code availability

MIRAGE is available at https://github.com/sceriff0/mirage under the MIT license. STARE is available as the stare-registration package (version 1.3.0) at https://github.com/sceriff0/stare under the MIT license, with the container image bolt3x/mirage-stare:1.0.0 on Docker Hub. FlowPath is available at https://github.com/sceriff0/flowpath under the MIT license, with documentation at https://flowpath.readthedocs.io/. Other container images are on Docker Hub. The StarDist model used for all analyses is available at https://huggingface.co/DSUnit/stardist (commit 68b94406104bb069a58b64f4c890375c7f2f15df). Benchmark scripts are available in the benchmarking branch of the MIRAGE repository.

## Acknowledgements

The authors thank the IT Department of the European Institute of Oncology (IEO) for technical support, including the provision and maintenance of computational resources and server infrastructure. We thank all the supporters of IEO through the 5×1000 financing.

## Author contributions

M.B., S.R. and Y.Z. conceived and supervised the study. A.C. performed the initial computational analyses. V.F. developed STARE, MIRAGE and FlowPath and performed the computational analyses, with input from A.D., C.B., G.F. and L.M. A.D. and C.B. performed the iterative staining and imaging. M.C., P.B. and S.C. provided the tissue sections and RNA-seq data from the PRESERVE study. C.B., S.R., V.F. and Y.Z. wrote the manuscript. All authors read and commented on the manuscript.

## Extended Data figure legends

**Extended Data Fig. 1.**
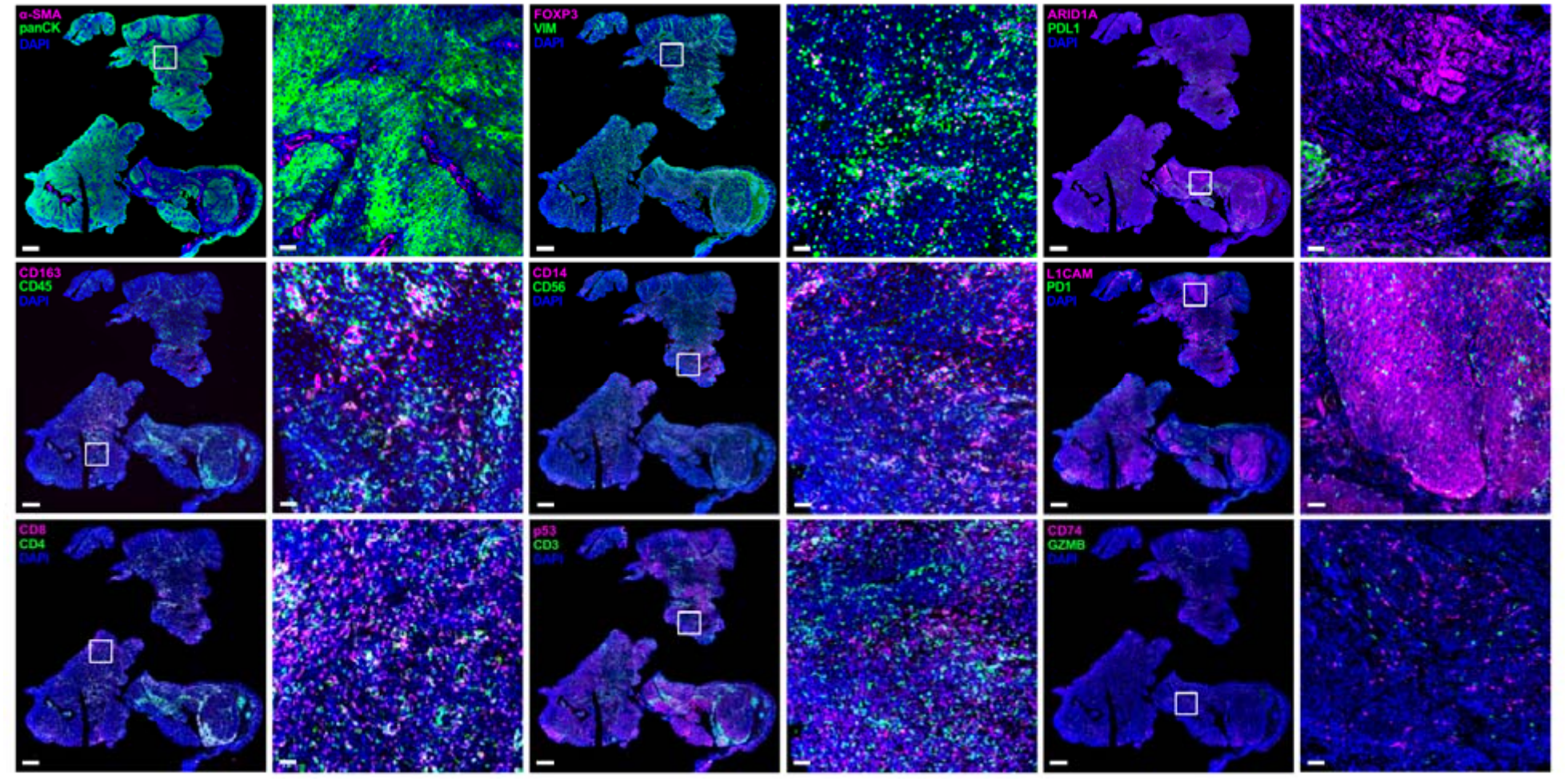
Nine staining rounds on one section. Whole-section images of each round with its two markers pseudo-colored (first marker, magenta; second, green) and DAPI (blue), each with an enlargement of the boxed field at right. Round 1, αSMA and panCK; round 2, CD163 and CD45; round 3, CD8 and CD4; round 4, FOXP3 and VIM; round 5, CD14 and CD56; round 6, p53 and CD3; round 7, ARID1A and PD-L1; round 8, L1CAM and PD-1; round 9, CD74 and GZMB. Scale bars, 500 µm (whole section) and 50 µm (enlargement).

**Extended Data Fig. 2.**
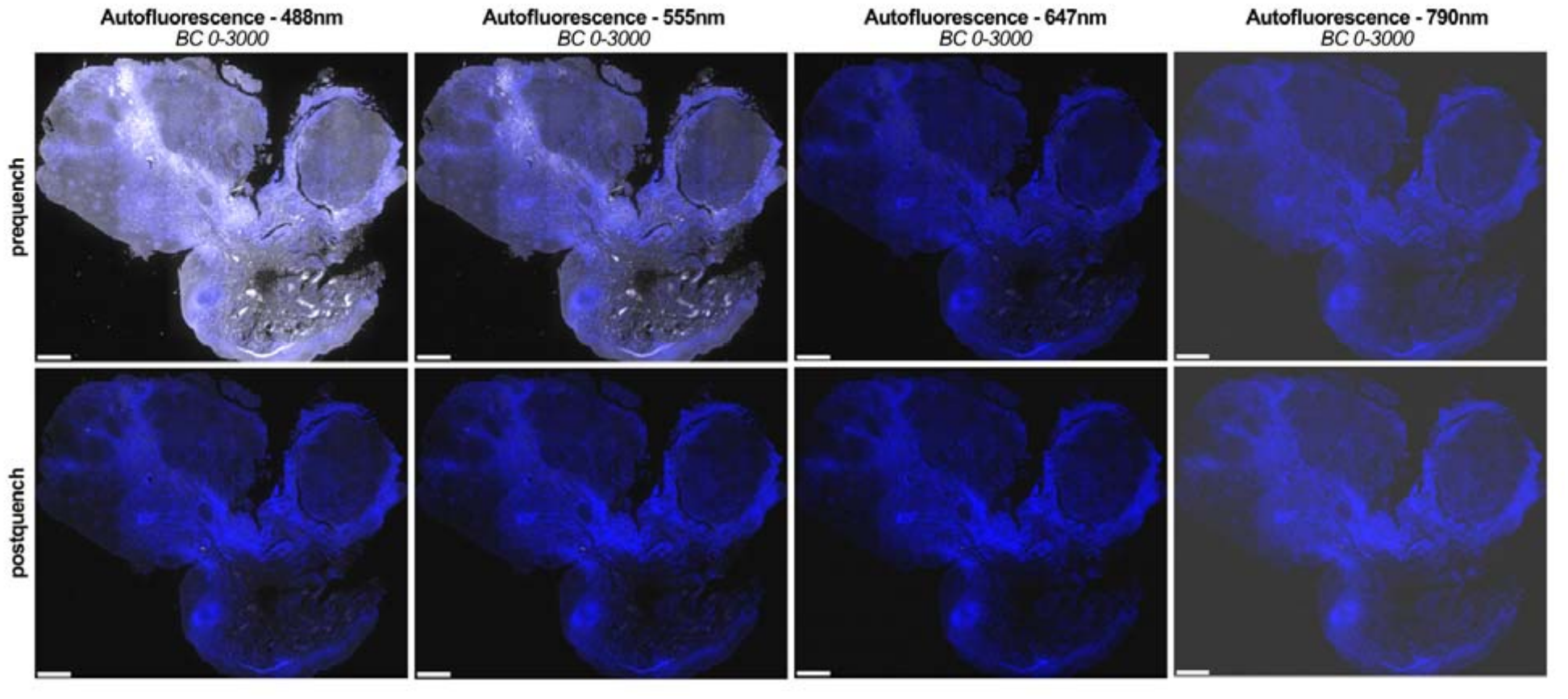
Autofluorescence before and after quenching. Whole-section images of one section before (top) and after (bottom) quenching in the 488, 555, 647 and 790 nm channels (left to right), acquired with identical settings and displayed at a brightness/contrast range of 0-3,000 gray levels. Scale bars, 400 µm.

**Extended Data Fig. 3.**
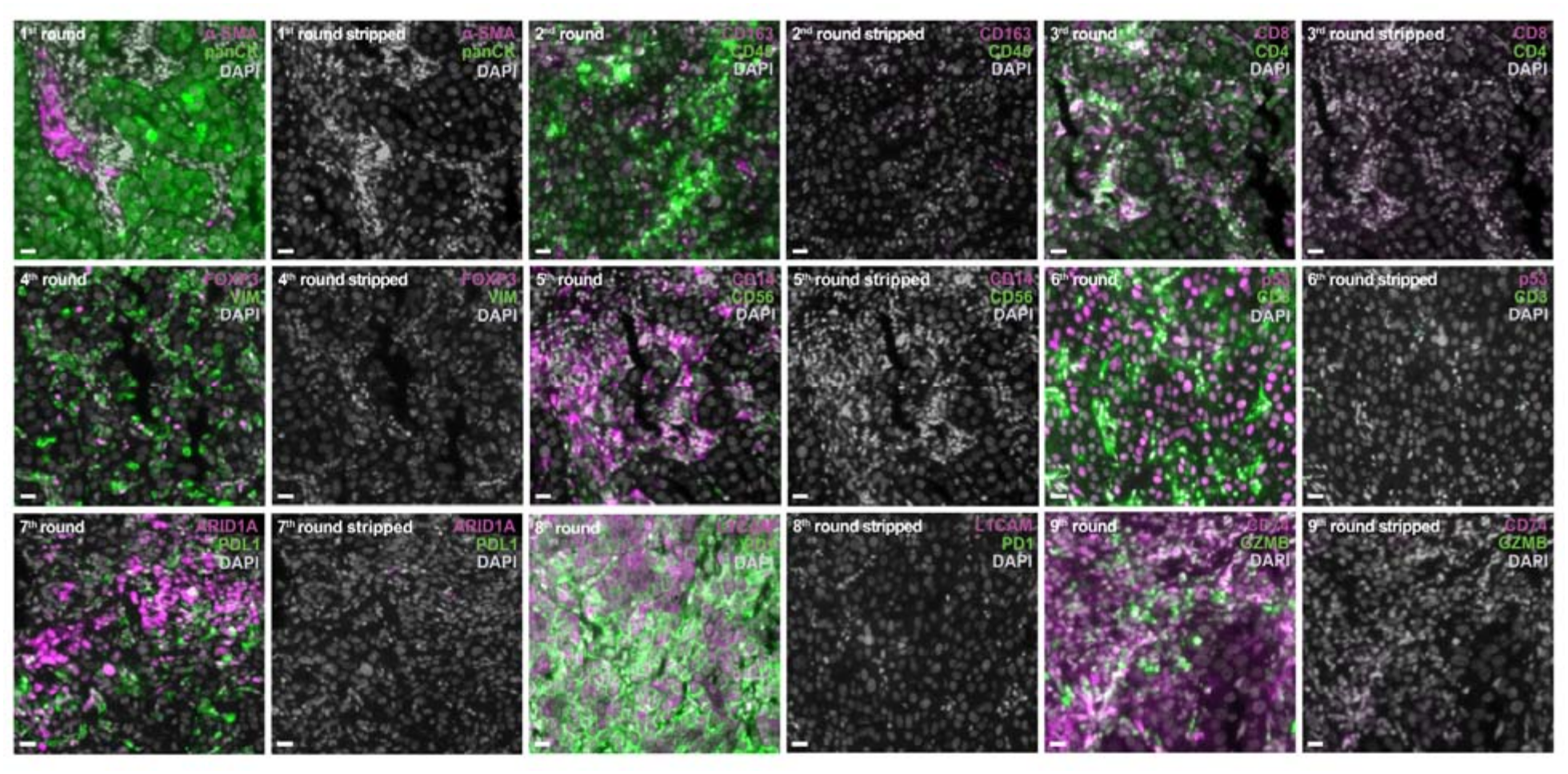
Antibody stripping between rounds. One field of a section imaged after staining (left) and after stripping (right) in each of the nine rounds, with the two markers of the round (magenta, green) and DAPI (gray). Within each round the two images were acquired with identical settings; no marker signal remains after stripping. Scale bars, 20 µm.

**Extended Data Fig. 4.**
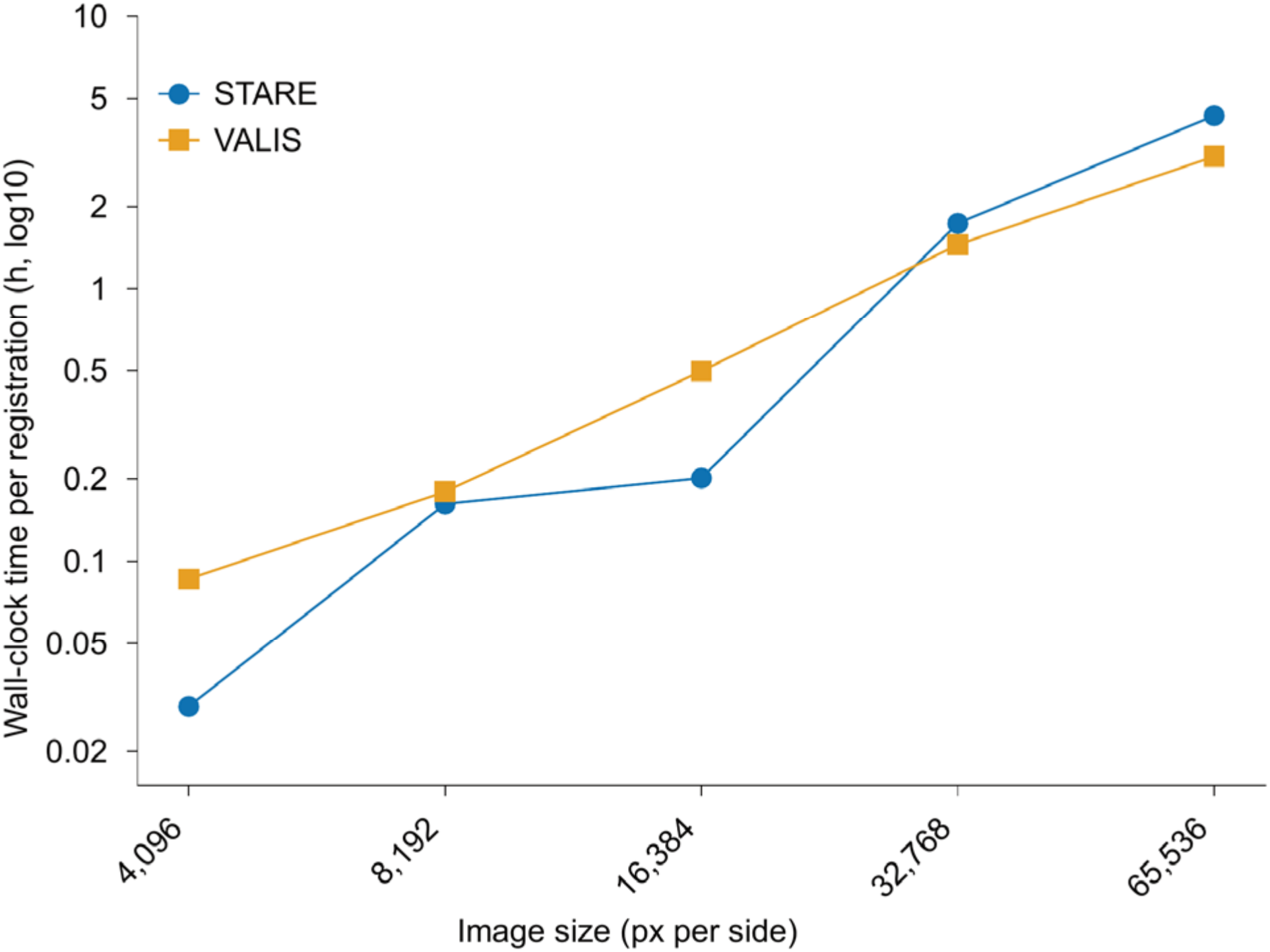
Wall-clock scaling of STARE and VALIS on synthetic images. Wall-clock time of one registration against slide size on the synthetic matrix (4,096 to 65,536 px per side), on log-log axes, one line per method with the fitted scaling exponent in the legend. Moving rounds were rotated by up to ±1°, translated by up to ±2% of the side and deformed by up to 5 µm (see Supplementary Note 7); each size was run once. The 4,096 px lower bound is set by VALIS, which rejects inputs at or below its non-rigid working size. Synthetic images do not reproduce tissue structure, so the matrix measures cost only (see Supplementary Note 7).

**Extended Data Fig. 5.**
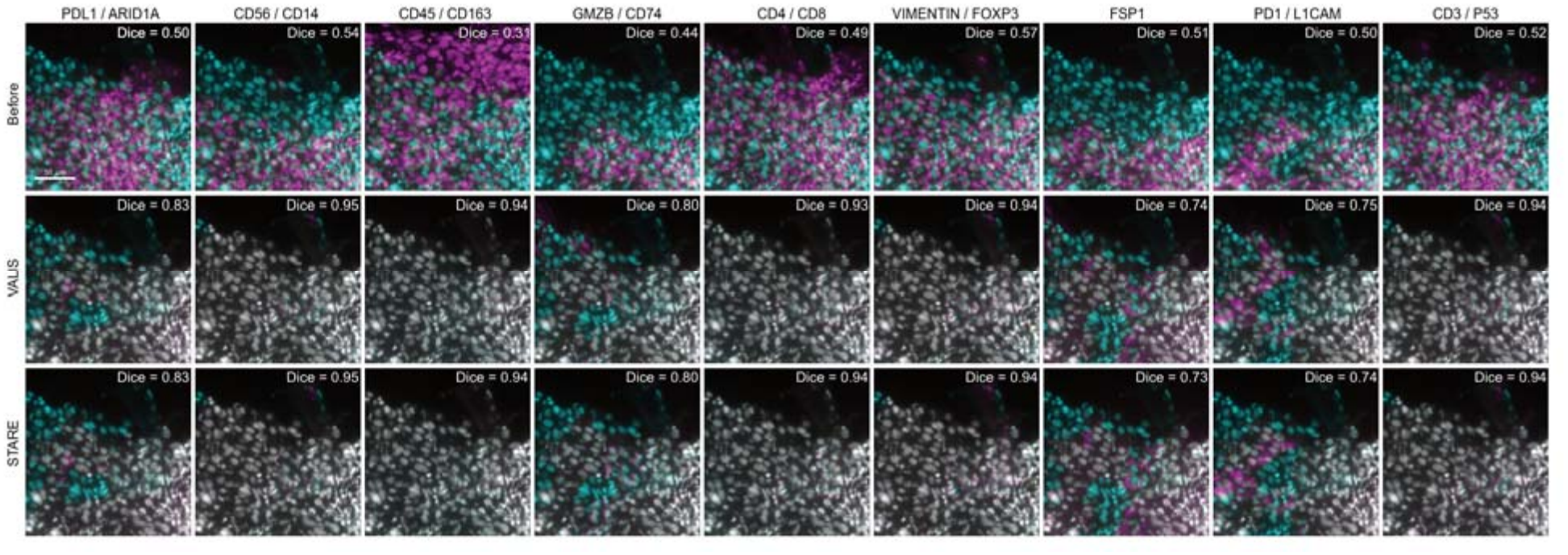
Matched fields registered by VALIS and STARE. Two-color DAPI overlays of one field (reference, cyan; moving, magenta) before registration (top), after VALIS (middle) and after STARE (bottom), one column per moving round, with the matched-pair nuclear Dice of the field in each image. The FSP1 column is the additional stain acquired outside the nine-round protocol (see Supplementary Note 6). Scale bar, 50 µm.

**Extended Data Fig. 6.**
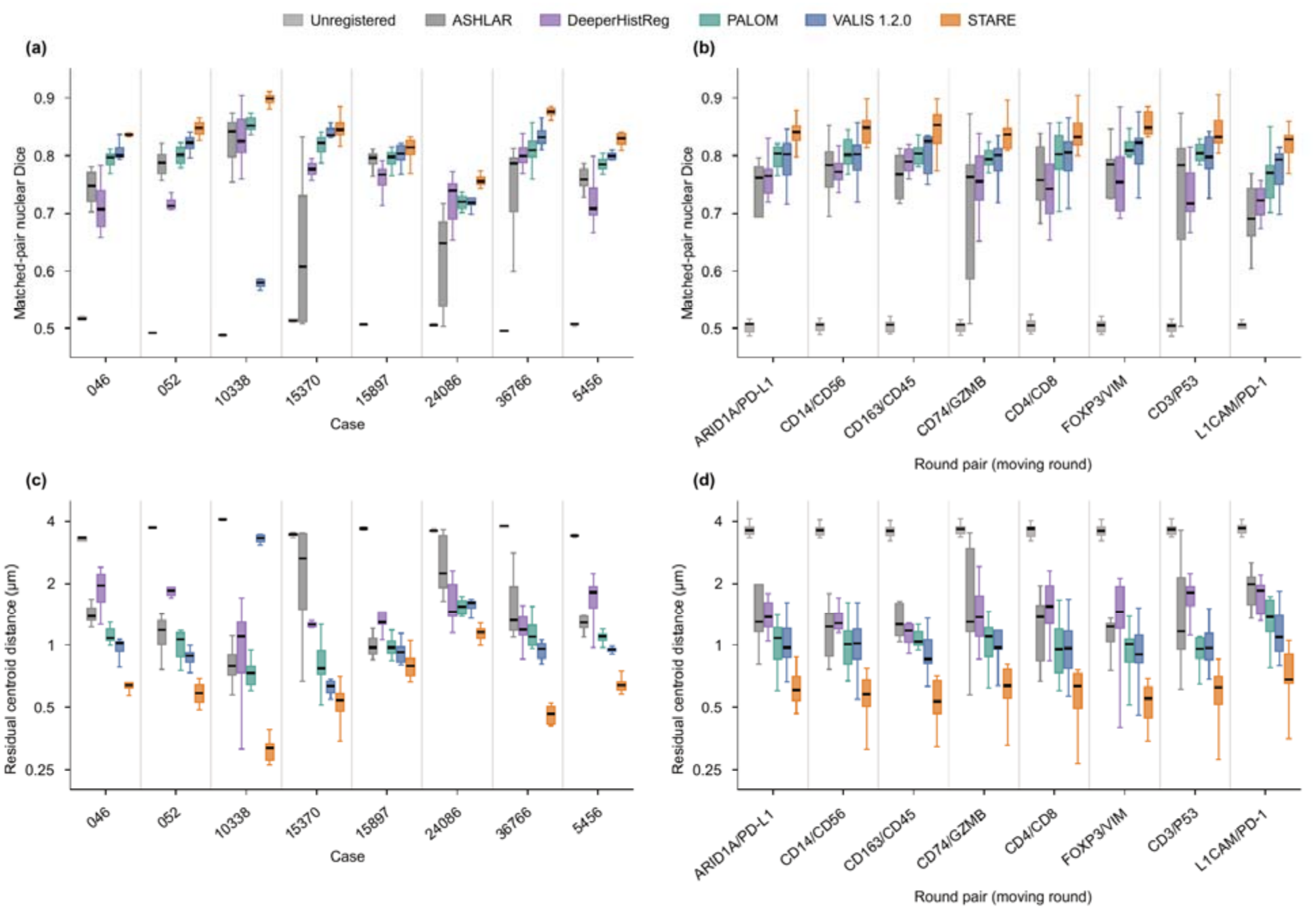
Registration accuracy by case and by round pair. a, Matched-pair nuclear Dice per method, grouped by case (one box per method and case over its round pairs). **b**, Matched-pair nuclear Dice per method, grouped by moving round (markers of the moving round; one box per method and round over the cases). **c,d**, Residual centroid distance (per-pair median, µm) of the same matched pairs, grouped as in a and b; log scale. Box plots as in Fig. 3: center line, median; box, quartiles; whiskers, 1.5 times the IQR. Methods: unregistered, STARE, VALIS 1.2.0 (register()), PALOM, DeeperHistReg (high-resolution preset, fluorescence setting, CPU) and ASHLAR (as shipped). Both metrics were computed as in Fig. 3b,c (see Supplementary Note 6); n = 64 round pairs from eight cases. STARE has the highest median Dice and the lowest median centroid distance in 8 of 8 cases and in every round type (per round pair, STARE had the highest Dice of the five methods in 58 of 64). In cases 15370 and 24086, three to four ASHLAR rounds lie at the unregistered value, in which ASHLAR replaced most moving-field positions by its stage-model prediction; in case 10338 every VALIS round lies at 0.57-0.62.

**Extended Data Fig. 7.**
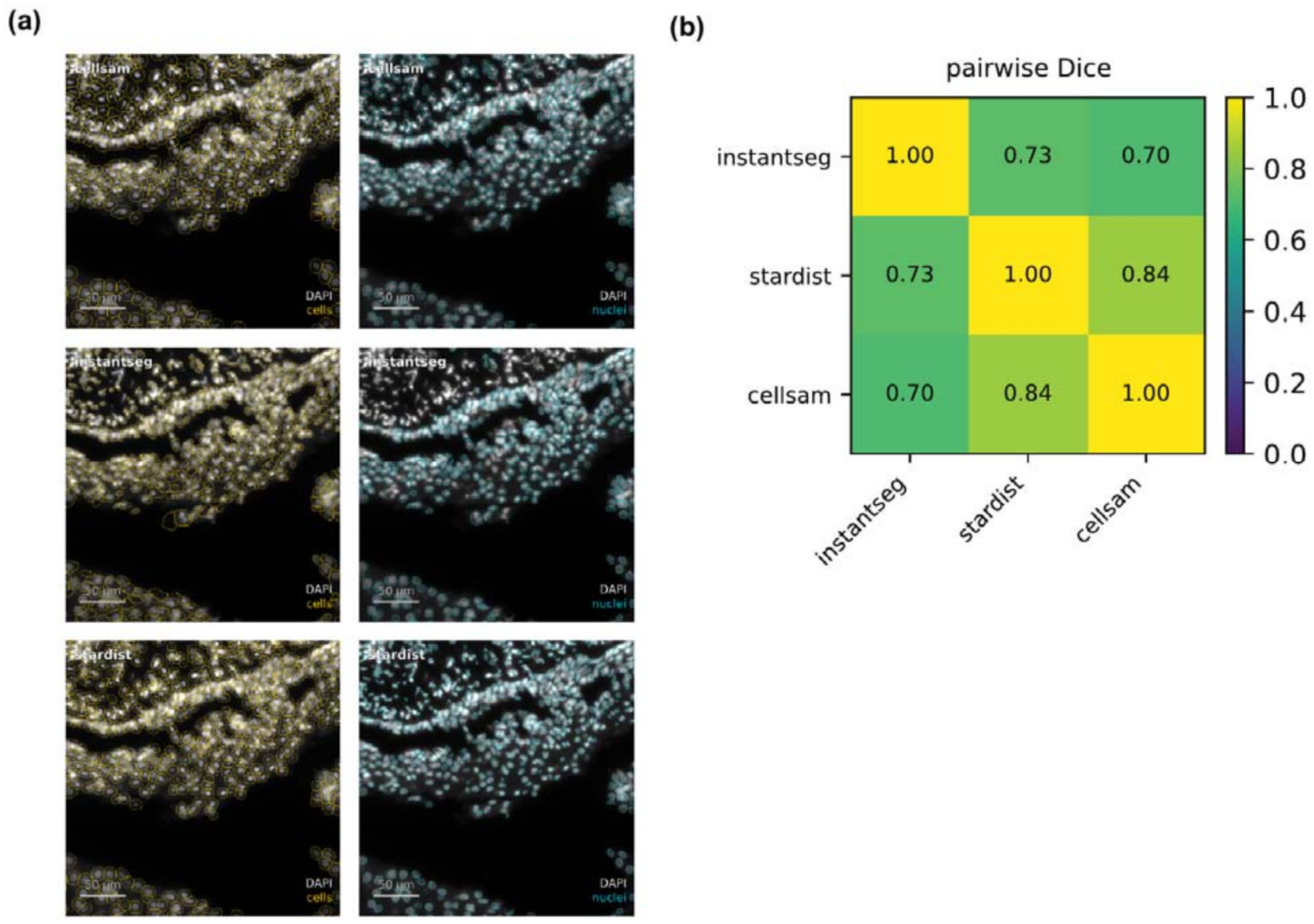
Comparison of the three segmentation backends. a, One region of a registered section segmented with CellSAM (top), InstanSeg (middle) and StarDist (bottom). Left, whole-cell outlines (yellow) over DAPI; right, nuclear outlines (cyan) over DAPI. StarDist and CellSAM segment nuclei and derive the cell mask by expanding each nucleus until neighboring cells meet; InstanSeg predicts nuclei and cells directly. Scale bars, 50 µm. b, Heat map of the pairwise agreement between backends on the same region, as the Dice coefficient between their whole-cell masks: 0.84 between StarDist and CellSAM, which share the expansion step, against 0.73 and 0.70 between InstanSeg and each of them.

**Extended Data Fig. 8.**
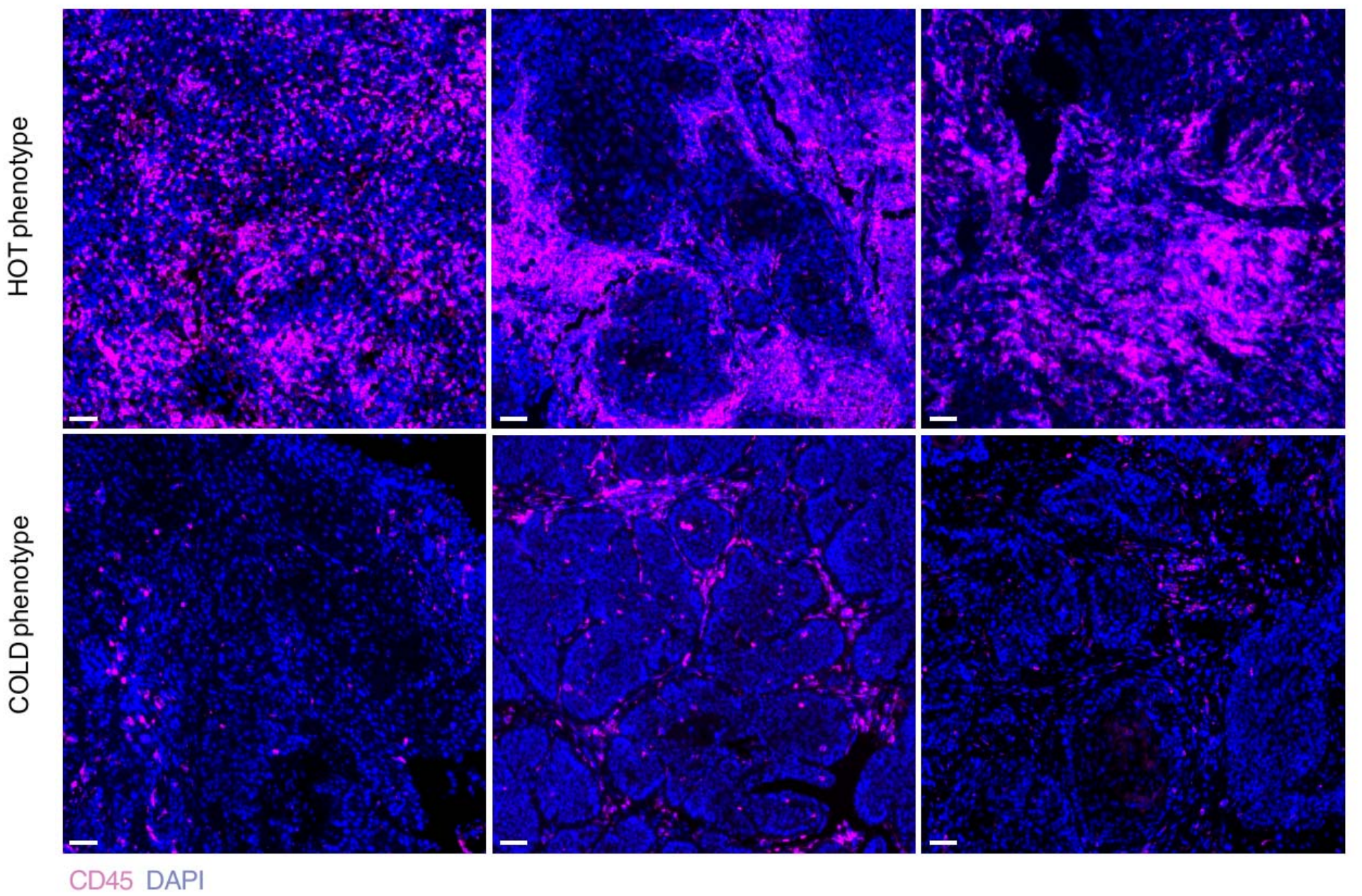
CD45 in the remaining hot and cold cases. Registered fields with DAPI (blue) and CD45 (magenta) for the three hot (top) and three cold (bottom) cases not shown in Fig. 6a, classed by transcriptomic phenotype^33^. Scale bars, 50 µm.

**Extended Data Fig. 9.**
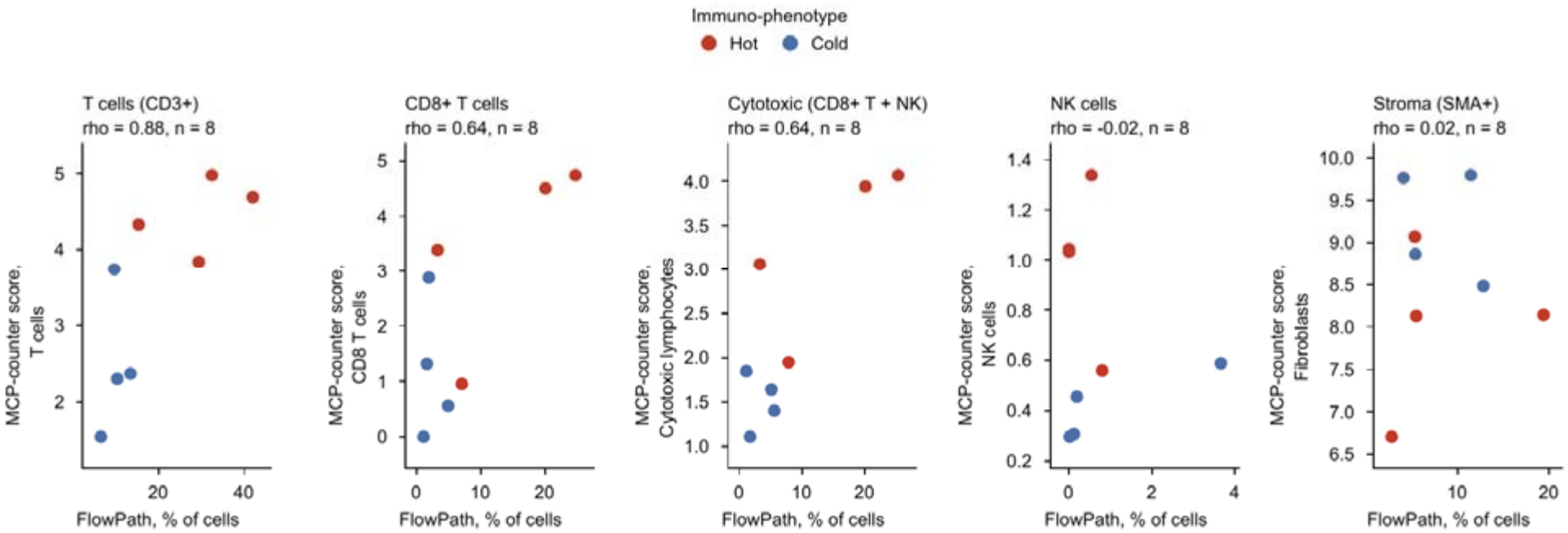
Imaging-derived population fractions against MCP-counter^34^ deconvolution. Per-case scatter (n = 8 cases) of the FlowPath fraction of each population against the MCP-counter score of the matching cell type, from RNA-seq of an adjacent section: T cells (CD3+), CD8+ T cells, cytotoxic lymphocytes (CD8+ T and NK cells), NK cells, and stroma (SMA+ cells, against the fibroblast score). Points are colored by immuno-phenotype (HOT or COLD), as in Fig. 6. Spearman rho is given in each panel and no line is fitted; MCP-counter scores are in arbitrary units.

## References

1. Hickey, J. W. et al. Spatial mapping of protein composition and tissue organization: a primer for multiplexed antibody-based imaging. Nat. Methods 19, 284–295 (2022). 10.1038/s41592-021-01316-y

2. Elhanani, O., Ben-Uri, R. & Keren, L. Spatial profiling technologies illuminate the tumor microenvironment. Cancer Cell 41, 404–420 (2023). 10.1016/j.ccell.2023.01.010

3. Goltsev, Y. et al. Deep profiling of mouse splenic architecture with CODEX multiplexed imaging. Cell 174, 968–981.e15 (2018). 10.1016/j.cell.2018.07.010

4. Rivest, F. et al. Fully automated sequential immunofluorescence (seqIF) for hyperplex spatial proteomics. Sci. Rep. 13, 16994 (2023). 10.1038/s41598-023-43435-w

5. Lin, J.-R. et al. High-plex immunofluorescence imaging and traditional histology of the same tissue section for discovering image-based biomarkers. Nat. Cancer 4, 1036–1052 (2023). 10.1038/s43018-023-00576-1

6. Kinkhabwala, A. et al. MACSima imaging cyclic staining (MICS) technology reveals combinatorial target pairs for CAR T cell treatment of solid tumors. Sci. Rep. 12, 1911 (2022). 10.1038/s41598-022-05841-4

7. Schwarz, J. S. et al. Approachable, agile, and precise spatial biology with the CellScape platform. Microsc. Today 32, 37–49 (2024). 10.1093/mictod/qaae088

8. Bolognesi, M. M. et al. Multiplex staining by sequential immunostaining and antibody removal on routine tissue sections. J. Histochem. Cytochem. 65, 431–444 (2017). 10.1369/0022155417719419

9. Lin, J.-R. et al. Highly multiplexed immunofluorescence imaging of human tissues and tumors using t-CyCIF and conventional optical microscopes. eLife 7, e31657 (2018). 10.7554/eLife.31657

10. Radtke, A. J., et al. IBEX: a versatile multiplex optical imaging approach for deep phenotyping and spatial analysis of cells in complex tissues. Proc. Natl Acad. Sci. USA 117, 33455–33465 (2020). 10.1073/pnas.2018488117

11. Schapiro, D. et al. MCMICRO: a scalable, modular image-processing pipeline for multiplexed tissue imaging. Nat. Methods 19, 311–315 (2022). 10.1038/s41592-021-01308-y

12. Muhlich, J. L. et al. Stitching and registering highly multiplexed whole-slide images of tissues and tumors using ASHLAR. Bioinformatics 38, 4613–4621 (2022). 10.1093/bioinformatics/btac544

13. Blampey, Q. et al. Sopa: a technology-invariant pipeline for analyses of image-based spatial omics. Nat. Commun. 15, 4981 (2024). 10.1038/s41467-024-48981-z

14. Windhager, J. et al. An end-to-end workflow for multiplexed image processing and analysis. Nat. Protoc. 18, 3565–3613 (2023). 10.1038/s41596-023-00881-0

15. Gatenbee, C. D. et al. Virtual alignment of pathology image series for multi-gigapixel whole slide images. Nat. Commun. 14, 4502 (2023). 10.1038/s41467-023-40218-9

16. Chen, Y.-A., Watson, C. & Beštak, K. PALOM: piecewise alignment for layers of mosaics, version 2026.4.1. Zenodo 10.5281/zenodo.17039346 (2026).

17. Wodzinski, M., Marini, N., Atzori, M. & Müller, H. RegWSI: whole slide image registration using combined deep feature-and intensity-based methods: winner of the ACROBAT 2023 challenge. Comput. Methods Programs Biomed. 250, 108187 (2024). 10.1016/j.cmpb.2024.108187

18. Wodzinski, M., Marini, N., Atzori, M. & Müller, H. DeeperHistReg: robust whole slide images registration framework. Preprint at 10.48550/arXiv.2404.14434 (2024).

19. Lotz, J. et al. Patch-based nonlinear image registration for gigapixel whole slide images. IEEE Trans. Biomed. Eng. 63, 1812–1819 (2016). 10.1109/TBME.2015.2503122

20. Di Tommaso, P. et al. Nextflow enables reproducible computational workflows. Nat. Biotechnol. 35, 316–319 (2017). 10.1038/nbt.3820

21. Garcia, D. Robust smoothing of gridded data in one and higher dimensions with missing values. Comput. Stat. Data Anal. 54, 1167–1178 (2010). 10.1016/j.csda.2009.09.020

22. Peng, T. et al. A BaSiC tool for background and shading correction of optical microscopy images. Nat. Commun. 8, 14836 (2017). 10.1038/ncomms14836

23. Schmidt, U., Weigert, M., Broaddus, C. & Myers, G. Cell detection with star-convex polygons. In Medical Image Computing and Computer Assisted Intervention - MICCAI 2018 (eds Frangi, A. F., Schnabel, J. A., Davatzikos, C., Alberola-López, C. & Fichtinger, G.) *Lecture Notes in Computer Science* Vol. 11071, 265–273 (Springer, 2018). 10.1007/978-3-030-00934-2_30

24. Goldsborough, T. et al. A novel channel invariant architecture for the segmentation of cells and nuclei in multiplexed images using InstanSeg. Preprint at bioRxiv 10.1101/2024.09.04.611150 (2024).

25. Marks, M. et al. CellSAM: a foundation model for cell segmentation. Nat. Methods 22, 2585–2593 (2025). 10.1038/s41592-025-02879-w

26. Bankhead, P. et al. QuPath: open source software for digital pathology image analysis. Sci. Rep. 7, 16878 (2017). 10.1038/s41598-017-17204-5

27. Marconato, L. et al. SpatialData: an open and universal data framework for spatial omics. Nat. Methods 22, 58–62 (2025). 10.1038/s41592-024-02212-x

28. Mattavelli, D. et al. A multiomic framework for predicting laryngo-esophageal dysfunction following induction chemotherapy in hypopharyngeal-laryngeal carcinoma. ESMO Open 11, 105933 (2026). 10.1016/j.esmoop.2025.105933

29. Hsu, J., Nguyen, K. T., Bujnowska, M., Janes, K. A. & Fallahi-Sichani, M. Protocol for iterative indirect immunofluorescence imaging in cultured cells, tissue sections, and metaphase chromosome spreads. STAR Protoc. 5, 103190 (2024). 10.1016/j.xpro.2024.103190

30. Linkert, M. et al. Metadata matters: access to image data in the real world. J. Cell Biol. 189, 777–782 (2010). 10.1083/jcb.201004104

31. Goldsborough, T., et al. InstanSeg: an embedding-based instance segmentation algorithm optimized for accurate, efficient and portable cell segmentation. Preprint at 10.48550/arXiv.2408.15954 (2024).

32. Virshup, I. et al. The scverse project provides a computational ecosystem for single-cell omics data analysis. Nat. Biotechnol. 41, 604–606 (2023). 10.1038/s41587-023-01733-8

33. Foy, J.-P. et al. Immunologically active phenotype by gene expression profiling is associated with clinical benefit from PD-1/PD-L1 inhibitors in real-world head and neck and lung cancer patients. Eur. J. Cancer 174, 287–298 (2022). 10.1016/j.ejca.2022.06.034

34. Becht, E. et al. Estimating the population abundance of tissue-infiltrating immune and stromal cell populations using gene expression. Genome Biol. 17, 218 (2016). 10.1186/s13059-016-1070-5

35. Tsujikawa, T. et al. Quantitative multiplex immunohistochemistry reveals myeloid-inflamed tumor-immune complexity associated with poor prognosis. Cell Rep. 19, 203–217 (2017). 10.1016/j.celrep.2017.03.037

36. Otsu, N. A threshold selection method from gray-level histograms. IEEE Trans. Syst. Man Cybern. 9, 62–66 (1979). 10.1109/TSMC.1979.4310076

37. Rublee, E., Rabaud, V., Konolige, K. & Bradski, G. ORB: an efficient alternative to SIFT or SURF. In Proc. 2011 International Conference on Computer Vision 2564–2571 (IEEE, 2011). 10.1109/ICCV.2011.6126544

