## Supplementary File 1 for "STARE enables whole-slide multiplexed immunofluorescence on conventional microscopes by bounded-memory non-rigid registration"

*^+^* These authors contributed equally: Valerio Fassi, Carolina Borriero.
* e-mail: [massimo.barberis@ieo.it](mailto:massimo.barberis@ieo.it), [simona.rodighiero@ieo.it](mailto:simona.rodighiero@ieo.it), [yinxiu.zhan@ieo.it](mailto:yinxiu.zhan@ieo.it)

#### Contents

Supplementary Notes
Supplementary Note 1. Experimental methods
Supplementary Note 2. MIRAGE pipeline and execution environment
Supplementary Note 3. Cross-round registration
Supplementary Note 4. Segmentation
Supplementary Note 5. Phenotyping with FlowPath
Supplementary Note 6. Registration-accuracy benchmark
Supplementary Note 7. Computational performance
Supplementary Note 8. Other benchmarked methods

Supplementary Tables
Supplementary Table 1. STARE parameters
Supplementary Table 2. Registration benchmark configurations and results
Supplementary Table 3. VALIS 1.2.0 benchmark parameters
Supplementary Table 4. Quantification settings and marker assignment

Supplementary References

### Supplementary Notes

#### Supplementary Note 1. Experimental methods

Staining, autofluorescence quenching, stripping and image acquisition were performed as described in Methods, following published iterative immunofluorescence protocols^1,2^. The composition of every solution, the reagents with catalog numbers and the acquisition throughput are given below. Extended Data Figs. 1-3 show the nine-round montage, the autofluorescence quench and the secondary-only controls after stripping.

##### Solutions

*Pretreatment solution.* 0.5% SDS in 62.5 mM Tris-HCl (pH 6.8), with 0.8% β-mercaptoethanol added immediately before use.

*Antigen retrieval solution.* 1 mM EDTA in 8 mM Tris-HCl (pH 8), prepared by 1:100 dilution of a 100× stock solution.

*Autofluorescence quenching solution.* 4.5% H₂O₂ and 24 mM NaOH in PBS, prepared fresh and applied under an LED lamp (Niello, L-QB1) positioned ~15 cm above the slide for 1 h at room temperature^3^ (Extended Data Fig. 2).

*Blocking buffer.* 14.6 mg/mL maleimide and 5% normal donkey serum in PBS.

*Washing buffer.* 40.3 mM Trizma HCl, 9.74 mM Trizma base, 154 mM NaCl, 100 mM sucrose, 0.02% Tween 20 and 0.01% NaN₃ in distilled water.

*Antibody buffer.* 100 µL normal donkey serum, 100 µL 5% NaN₃ and 0.38 g trehalose in 10 mL washing buffer.

*Stripping solution.* 1% SDS in 31.25 mM Tris-HCl (pH 6.8), with 20 mM dithiothreitol (DTT) added immediately before incubation.

*Glycerol mounting medium.* 1.5% DABCO (1,4-diazabicyclo[2.2.2]octane) and 70% glycerol in PBS.

*50% saturated sucrose.* 100 g sucrose per 100 mL distilled water with 0.5% NaN₃, stored at 4 °C.

*Storage buffer.* 50 mL glycerol and 10 mL 50% saturated sucrose in washing buffer to a final volume of 100 mL.

##### Acquisition throughput

One whole-slide acquisition, as 2,048 × 2,048 px fields of view (FOVs) with 10% overlap at a pixel size of 0.325 µm (see Methods), took up to 1 h for a section spanning approximately 40,000 × 40,000 pixels, corresponding to an imaged area of 1.7 cm². Staining and stripping run on several sections in parallel, so throughput was limited by imaging time and microscope availability. With one full day of microscope access, we estimate that up to approximately ten slides can be carried through each round, with their whole-slide images (WSIs) acquired sequentially; the number depends on section size.

##### Reagents

| Reagent or resource | Source | Identifier |
| --- | --- | --- |
| **Antibodies** |  |  |
| Alexa Fluor 790 donkey anti-rabbit IgG (H + L) secondary antibody | Jackson ImmunoResearch Labs | Cat# 711-655-152, RRID:AB_2340628 |
| Alexa Fluor Plus 647 donkey anti-mouse IgG (H + L) secondary antibody | Thermo Fisher Scientific | Cat# A32787, RRID:AB_2762830 |
| Alexa Fluor 750 goat anti-rabbit IgG (H + L) secondary antibody | Thermo Fisher Scientific | Cat# A-21039, RRID:AB_2535710 |
| Anti-CD14 (mouse; 1:300 working dilution) | Abcam | Cat# ab181470, RRID:AB_2725781 |
| Anti-CD163 (mouse; 1:500 working dilution) | MS Validated Antibodies | Cat# MSVA-163M |
| Anti-CD3 (rabbit; 1:200 working dilution) | MS Validated Antibodies | Cat# MSVA-003R |
| Anti-CD4 (rabbit; 1:200 working dilution) | MS Validated Antibodies | Cat# MSVA-004R |
| Anti-CD45 (rabbit; 1:200 working dilution) | MS Validated Antibodies | Cat# MSVA-045R |
| Anti-CD74 (mouse; 1:300 working dilution) | BioLegend | Cat# 326802, RRID:AB_893401 |
| Anti-CD8 (mouse; 1:500 working dilution) | Abcam | Cat# ab17147, RRID:AB_443686 |
| Anti-cytokeratin, pan (rabbit; 1:200 working dilution) | MS Validated Antibodies | Cat# MSVA-000R |
| Anti-FOXP3 (mouse; 1:500 working dilution) | Abcam | Cat# ab20034, RRID:AB_445284 |
| Anti-granzyme B (rabbit; 1:100 working dilution) | Abcam | Cat# ab4059, RRID:AB_304251 |
| Anti-CD56 (rabbit; 1:150 working dilution) | MS Validated Antibodies | Cat# MSVA-056R |
| Anti-NCAM-L1 (L1CAM) (mouse; 1:20 working dilution) | Santa Cruz Biotechnology | Cat# sc-53386, RRID:AB_628937 |
| Anti-p53 [DO-1] (mouse; 1:500 working dilution) | Abcam | Cat# ab1101, RRID:AB_297667 |
| Anti-PD-L1 (rabbit; 1:100 working dilution) | MS Validated Antibodies | Cat# MSVA-711R |
| Anti-PDCD1 (PD-1) (rabbit; 1:200 working dilution) | Sigma-Aldrich | Cat# HPA035981, RRID:AB_10669664 |
| Anti-vimentin (rabbit; 1:1,000 working dilution) | Abcam | Cat# ab92547, RRID:AB_10562134 |
| Anti-αSMA (mouse; 1:200 working dilution) | Agilent | Cat# M0851, RRID:AB_2223500 |
| Anti-ARID1A (mouse; 1:200 working dilution) | Atlas Antibodies | Cat# AMAb91192, RRID:AB_2637273 |
| **Chemicals** |  |  |
| 1,4-Diazabicyclo[2.2.2]octane (DABCO) | Sigma-Aldrich | Cat# D27802-100G |
| 4′,6-Diamidino-2-phenylindole (DAPI) | Sigma-Aldrich | Cat# 32670-25MG-F |
| D-(+)-Trehalose dihydrate | Sigma-Aldrich | Cat# T9531-25G; CAS: 6138-23-4 |
| Dithiothreitol (DTT) | Thermo Fisher Scientific | Cat# R0862 |
| EDTA | Thermo Fisher Scientific | Cat# 15576028 |
| Ethanol absolute | PanReac AppliChem ITW Reagents | Cat# 131086.1212; CAS: 64-17-5 |
| Glycerol | Sigma-Aldrich | Cat# 15523-1L-M; CAS: 56-81-5 |
| Hydrogen peroxide solution (H₂O₂) | Sigma-Aldrich | Cat# H1009-100ML; CAS: 7722-84-1 |
| Maleimide | Sigma-Aldrich | Cat# 129585-2G; CAS: 541-59-3 |
| Normal donkey serum | Jackson ImmunoResearch | Cat# 017-000-121 |
| Phosphate-buffered saline (PBS) | Microgem laboratory research | Cat# TL1006-500ML |
| Sodium azide (NaN₃) | Sigma-Aldrich | Cat# S8032 |
| Sodium chloride (NaCl) | Sigma-Aldrich | Cat# 71376-1KG; CAS: 7647-14-5 |
| Sodium dodecyl sulfate (SDS) | Sigma-Aldrich | Cat# 71736; CAS: 151-21-3 |
| Sodium hydroxide (NaOH) | Sigma-Aldrich | Cat# S5881; CAS: 1310-73-2 |
| D-(+)-Saccharose (sucrose) | Sigma-Aldrich | Cat# S7903; CAS: 57-50-1 |
| Triton X-100 | Sigma-Aldrich | Cat# X100; CAS: 9002-93-1 |
| Trizma base | Sigma-Aldrich | Cat# T8524; CAS: 77-86-1 |
| Trizma hydrochloride | Sigma-Aldrich | Cat# T3253-500G; CAS: 1185-53-1 |
| Tween 20 | Sigma-Aldrich | Cat# P1379; CAS: 9005-64-5 |
| Xylene | Sigma-Aldrich | Cat# 534056 |
| β-Mercaptoethanol | Sigma-Aldrich | Cat# 63689; CAS: 60-24-2 |

#### Supplementary Note 2. MIRAGE pipeline and execution environment

MIRAGE runs each process in its own version-pinned container and dispatches work per patient, round and marker channel. The parameter registration_method selects the registration mode: tiled runs STARE and valis runs VALIS. The shipped default is tiled; the cohort was registered with tiled.

*Resource requests.* Memory and wall-clock requests scale with the attempt number on a retry; CPU requests do not. The anchor and each tile task request 2 CPUs and 2 h, the slide-wide solve 1 CPU and 8 h, and each resampling task 4 CPUs and 4 h. Their memory requests derive from the window each task reads, with floors of 2 GB (anchor), 4 GB (tile task) and 4 GB (resampling task) that apply at the default parameters; the slide-wide solve requests a fixed 2 GB (Supplementary Table 1). The VALIS process requests 8 CPUs, 64 GB doubled on each of at most three retries up to 512 GB, and 24 h multiplied by the attempt number. Segmentation requests 8 CPUs and 32, 64 or 128 GB for merged inputs below 10 GB, of 10-30 GB or above 30 GB, and quantification 1 CPU and 128 GB, so the memory bound of STARE applies to registration and not to the whole pipeline.

*Retry policy.* A task is retried, up to three times, on exit status 104, 134, 135, 137, 139, 140 or 143; any other error stops the run after running tasks finish. VALIS registration is also retried on exit status 1, and quality-control tasks on any exit status from 130 to 145.

#### Supplementary Note 3. Cross-round registration

Registration maps every moving round of a patient onto the reference round declared in the samplesheet (is_reference), on the nuclear channel that every round carries; a patient without a declared reference is rejected. STARE (registration_method = tiled) measures displacement vectors tile by tile and fits one slide-wide displacement field (Fig. 2a). VALIS^4^ (registration_method = valis) is retained as an alternative registrar.

##### 3.1. VALIS

MIRAGE's VALIS mode runs the call benchmarked in Fig. 3: valis-wsi 1.2.0 with register() at its defaults (reg_valis_mode = default; Supplementary Table 3), the registration channel being passed by index (the nuclear channel, index 0) rather than found by VALIS from the channel name; a second option (reg_valis_mode = hires) runs the high-resolution example of the VALIS documentation. The default call, register(), estimates a rigid transform at 512 px and a non-rigid displacement field at 2,048 px, and the reported row is scored after register(). register_micro() at its default 4,096 px, and the high-resolution example of the VALIS documentation (MicroRigidRegistrar, register_micro() at 0.25 of the longest side of the smallest slide), were less accurate than register() in every case (median Dice 0.52 and 0.63 against 0.80; Supplementary Table 2). We passed the non-rigid class unforced, so VALIS chose its registrar by its own memory threshold (10 GB in valis-wsi 1.2.0).

##### 3.2. STARE

STARE (stare-registration 1.3.0) was run as described in Methods, with the parameters in Supplementary Table 1. The derivations below give the size of every window a task reads, the size of the arrays the slide-wide solve holds, the memory of each process, and the condition under which the displacement field is invertible.

*Anchor.* The rotation sweep runs on 256 px copies of the overview image (the nuclear channel reduced so that its longest side is at most reg_tiled_coarse_max_dim, 1,024 px). At this size one pixel of a 70,000 px slide spans ~276 full-resolution pixels (~90 µm at 0.325 µm/px), larger than a nucleus, so the sweep scores the tissue outline rather than individual nuclei and is suited to the large rotations of a re-mounted section. Refinement on the 1,024 px overview image works at ~69 full-resolution pixels (~22 µm) per overview-image pixel, and upsampled cross-correlation places the translation to 0.1 overview-image pixel. The quarter-resolution first pass of each tile task then recovers residual displacements of up to one stride, which allows the anchor to be coarse.

*Tile tasks.* At a stride s = 64 px and correlation windows of 2s = 128 px, a tile core of c = 2,048 px holds (c/s)² = 1,024 lattice nodes. Each tile task decodes its core plus a read margin m = 3s = 192 px on every side. A window centered on a node at the edge of the core extends s px beyond the core, and the displacement of up to two strides that the two correlator passes recover shifts it by up to 2s px more, so the margin is 3s. The read window, (c + 2m)² = 2,432² ≈ 5.9 × 10⁶ px, is independent of slide size.

*Range gate.* The solve accepts a displacement vector only when its length is below the range gate (reg_tiled_max_disp, which defaults to reg_tiled_halo; 256 px). The first correlator pass measures up to one stride (64 px) beyond M0, and the second pass is bounded by its 128 px window to about ±64 px, so the residual displacement STARE recovers after the anchor is up to about two strides per axis (±128 px, ~±42 µm at 0.325 µm/px). The range gate lies above this capture range and does not bind.

*Slide-wide solve.* The solve holds one displacement vector per lattice node, (W/s)(H/s) nodes for a slide of W × H px: ~1.2 × 10⁶ nodes for a 70,000 × 70,000 px slide, whose two float64 components occupy ~19 MB. It also holds several lattice-sized working arrays, among them the held-out errors of the block cross-validation for 21 candidate smoothing parameters (~200 MB at 1.2 × 10⁶ nodes), so its memory grows with slide area, and only the tile tasks have memory independent of slide size. On the cohort, the solve peaked at 0.19-1.20 GB per round pair and the tile tasks at 0.68-0.69 GB (see Supplementary Note 7). The bisquare weights of the DCT-PLS fit^5^ down-weight a confident but locally wrong displacement vector, and its penalty fills lattice nodes without one. The smoothing parameter is selected once per slide by spatial block cross-validation from the slide's own displacement vectors, so the smoothing has no threshold to sweep; the acceptance constants are fixed (Supplementary Table 1).

*Memory of each process.* Peak RSS measured per STARE process on uint16 slides on a workstation (macOS, arm64) was 0.25 GB for the anchor with a 512 px overview image and 0.43 GB with 1,024 px; 1.27 GB for a tile task at a stride of 64 px (2,432² px read window), 1.65 GB at 128 px and 2.17 GB at 256 px; and 1.42 GB for a resampling task with a 1,024 px output tile. On the cluster, the tile tasks of the cohort peaked at 0.68-0.69 GB and the resampling tasks at up to 2.4 GB per case (see Supplementary Note 7), within their 4 GB requests. The solve peak of up to 1.2 GB per case is within the 2 GB first-attempt request of the pipeline, raised from 1 GB after cohort-sized solves exceeded it and passed only on the retry.

*Resampling.* The inverse mapping is solved on an 8 px grid of output positions y by the fixed-point iteration x_k+1_ = y − u(x_k_), where u is the displacement field, until the change falls below 0.001 px (at most 50 iterations). The iteration converges when the Lipschitz constant L of u is below 1, which is also the condition under which the mapping x ↦ x + u(x) is invertible, so a field with L < 1 cannot fold. STARE computes L as the largest operator norm of the Jacobian of the interpolated field and reports it, with a flag for L < 0.5, for every slide: on the cohort, L was 0.059 (median; range 0.014-0.210 over the 64 round pairs), the smallest det(I + J) was 0.84, and every field was flagged L < 0.5. Bilinear interpolation forms a convex combination of neighboring pixels, so a non-negative image cannot overshoot below zero, as a cubic kernel can.

#### Supplementary Note 4. Segmentation

For the cohort we used StarDist^6^ with a custom model, the pipeline default, specified by segmentation_model as a Hugging Face reference pinned to one commit and cached in segmentation_model_dir for offline use, published at https://huggingface.co/DSUnit/stardist (commit 68b94406104bb069a58b64f4c890375c7f2f15df; 32 rays, 2 × 2 grid, U-Net of depth 3, trained on 256 px patches). The model was fine-tuned from the pretrained 2D_versatile_fluo model on 118 DAPI fields of 256 × 256 px with 10,057 manually annotated nuclei, split 90/10 into training and validation fields (random seed 10). Training ran for 200 epochs of 10 steps at batch size 8 with a learning rate of 10^-4^, with random flips, rotations and intensity scaling as augmentation; the learning rate was halved, and training stopped, after 50 epochs without an improvement of at least 0.001 in the validation probability loss. The weights with the lowest validation loss were kept, and the object probability and non-maximum-suppression thresholds (0.61 and 0.3) were optimized on the validation fields. Training data, configuration and script are available on request.

#### Supplementary Note 5. Phenotyping with FlowPath

FlowPath is a QuPath^7^ extension, released under the MIT license for QuPath 0.7.0 independently of MIRAGE, that gates the cells QuPath imports from the MIRAGE GeoJSON down a declared population hierarchy on the <marker>: <compartment>: <statistic> measurement keys (see Methods). A hierarchy is saved as flowpath.json with the type, marker or marker pair, compartment, statistic and threshold or vertices of every gate, and can be reopened on another slide.

For this study we used one-dimensional gates on whole-cell median intensities throughout, with the hierarchy of Fig. 5a. The hierarchy contains no myeloid or B-cell gate, so myeloid and B cells fall into one CD45^+^CD3^−^CD56^−^ population. CD163 and CD14 were imaged in rounds 2 and 5 but not gated, the panel carries no B-cell marker, and CD74, L1CAM, p53, PD-L1, PD-1 and ARID1A were imaged for annotation and were not used for phenotype calling.

The fractions of Fig. 6 are marker-positive fractions: cells at or above the threshold of one marker, judged independently of the hierarchy, over all segmented cells inside the tissue annotation of the case. They are not the terminal populations of the hierarchy, so, for example, CD4^+^ cells include CD4^+^ cells outside the T-cell branch, and the CD3^+^ count can exceed the CD45^+^ count in a case.

#### Supplementary Note 6. Registration-accuracy benchmark

Results are counted in round pairs, n = 64 from eight cases: the eight moving rounds of the nine-round protocol, each against the reference round (round 1, αSMA and pan-cytokeratin). Two further stains acquired on these sections lie outside the protocol and were not scored: a repeat of the reference round’s markers (six cases) and an additional FSP1 stain, with L1CAM repeated in six of the eight cases. They were registered together with the protocol rounds, so the costs in Supplementary Note 7 and in Supplementary Table 2 include them; restricting the accuracy results to these 64 pairs changed no conclusion (on all 78 registered pairs, median Dice was 0.84 for STARE and 0.80 for VALIS).

*STARE.* The reported row ran with the default STARE parameters. The anchor-only row reads M0 from the reported run. M0 alone reached a median Dice of 0.57 (interquartile range (IQR) 0.52-0.66; matched-fraction excess 0.53, against 0.00 unregistered), so the tiled non-rigid stages raised median Dice from 0.566 to 0.838 (by 0.272). The solve selects its smoothing from each slide’s own displacement vectors (see Supplementary Note 3.2).

*VALIS.* valis-wsi 1.2.0 was run as shipped, once per case, and each run yields its stages: rigid (median Dice 0.52), register() (0.80, the reported row) and register_micro() (0.52). The high-resolution example of its documentation yields rigid (0.69), non-rigid (0.81) and micro (0.63).

*PALOM, DeeperHistReg and ASHLAR.* PALOM 2026.4.1^8^ was run with its documented recipe (see Supplementary Note 8.2), and its affine stage is reported as a separate row. DeeperHistReg 1.0.1^9^, which implements RegWSI^10^, was run with the high-resolution preset (default_initial_nonrigid_high_resolution), each with and without the fluorescence setting, on CPU and on an NVIDIA H200 GPU. The reported row is the high-resolution preset with the fluorescence setting on CPU. The high-resolution preset reached a median Dice of 0.76-0.77 and a centroid distance of 1.33 µm in all four runs (fluorescence or default setting, CPU or GPU). The fluorescence setting and the device therefore changed accuracy by at most 0.01. ASHLAR 1.20.0^11^ was run on pseudo-FOVs (see Supplementary Note 8.1). The reported row is ASHLAR as shipped, with 0.2% reference-tile noise and the default 15 µm maximum shift; placing the moving pseudo-FOVs by M0 before ASHLAR ran did not change its Dice (Supplementary Table 2). ASHLAR replaced a median of 60% (plain) and 62% (M0-placed) of moving-field positions by its stage model; in cases 15370 and 24086, three to four rounds stayed near the unregistered Dice.

*Masks and pairing.* A pair was admissible when its centroids lay within 1.5 r̄, where r̄ = √(Ā/π) is the equivalent radius of the median area Ā of the expanded outlines of the two rounds pooled.

*Matched fraction.* Because the rigid stage differs between methods, so do the matched sets. The matched fraction, matched pairs over the smaller of the two nucleus counts, was 0.93-0.94 for STARE, VALIS, PALOM, DeeperHistReg and ASHLAR, 0.90 for the STARE anchor-only row and 0.63 for the unregistered condition. Dice and centroid distance are summarized over all 64 round pairs for every method. On bare nuclei (own admissibility radius), median Dice was 0.83 for STARE, 0.78 for VALIS, 0.77 for PALOM, 0.72 for ASHLAR, 0.70 for DeeperHistReg and 0.43 for the unregistered condition. Pairing by mutual nearest neighbor over the whole pair gave 0.87, 0.83, 0.82, 0.79 and 0.79 for STARE, VALIS, PALOM, ASHLAR and DeeperHistReg, and solving every component exactly gave 0.83, 0.80, 0.79, 0.76 and 0.76; STARE ranked first under every pairing.

*Results.* For each comparison of STARE with another method, the 64 per-pair differences were compared by a two-sided Wilcoxon signed-rank test (normal approximation), Holm-corrected over the five comparisons for each metric. Because the round pairs of a case come from one section and are not independent, the test was repeated at the case level: the per-pair differences were reduced to their median within each case, and the eight case medians were compared by an exact two-sided Wilcoxon signed-rank test, Holm-corrected in the same way. STARE reached a higher matched-pair nuclear Dice than VALIS in all eight cases (per-pair median difference 0.030, IQR 0.013-0.041; STARE higher in 62 of 64 round pairs) and a lower residual centroid distance (per-pair median difference −0.34 µm, IQR −0.45 to −0.15; STARE lower in all 64 round pairs). Against PALOM, DeeperHistReg, ASHLAR and the unregistered condition, STARE was higher in Dice in every case, in 60 of 64 round pairs against DeeperHistReg and in 64 of 64 against the others, and lower in centroid distance in every case, in 62 of 64 round pairs against DeeperHistReg and in 64 of 64 against the others. The Holm-corrected P was 1.8 × 10⁻¹¹ against every method for both metrics (n = 64 round pairs from eight cases; Fig. 3b,c; Extended Data Fig. 6). At the case level, STARE was better in all eight cases in every comparison, which gives P = 0.0078, the smallest attainable with eight cases (0.039 for both metrics after Holm correction). Per case, STARE had the highest median Dice and the lowest median centroid distance in 8 of 8 cases (margin over the runner-up 0.009-0.047 in Dice). VALIS was least accurate in case 10338 (median Dice 0.58 against 0.90 for STARE), in all eight of its rounds.

#### Supplementary Note 7. Computational performance

Registration cost (Fig. 3d,e) was measured on the eight cohort cases at native size (reference frames 13,107-40,755 px on the short side and 14,950-72,090 px on the long side; 1.8-10.2 gigapixels of moving image per case), with every method, VALIS included, run through the benchmark harness on the same nodes. For the STARE stage jobs, CPU time is the user plus system time of the job and the children it waited for, and peak RSS is the ru_maxrss of the largest single process (wait4 rusage). For the other methods, CPU time was read from the cgroup counter of the job (rusage where none was available) and peak RSS as the largest simultaneous sum of resident set sizes over the process tree, sampled every 0.2 s; sampling can miss a short peak, and the two instruments differ. The anchor, tile and solve jobs of STARE were requested as in the pipeline (2, 4 and 1 GB, multiplied by the attempt number); every other job was requested on a ladder of 16, 64, 256, 512 and 700 GB, VALIS starting at 256 GB with a fixed 10 GB Java heap. A job killed for memory was rerun one rung up, a job lost to the node, out of time or killed by a signal was rerun once at the same rung (with twice the time limit after a timeout), and every attempt, failed or not, was recorded; no STARE, VALIS or PALOM job was rerun, and no round pair was lost. GPU time, wall-clock time multiplied by the allocated GPUs, was recorded for DeeperHistReg only, on one NVIDIA H200.

The wall-clock time of one STARE round pair is that of the anchor, the longest tile task and the solve, its tile tasks running in parallel. Running every tile task and round pair of a case at once requires a median of about 4,800 CPUs (1,000-8,400), two per tile task; in the benchmark each round pair ran as its own launch, with up to 364 CPUs in use at once (median 269). For the other methods, memory that the writer allocates and frees is not counted in peak RSS, but memory a writer that runs between two results leaves resident is. The STARE anchor-only row shares the launch of the full STARE run and has no separate cost.

VALIS used 40-fold the peak RSS of STARE (median over the eight cases of the per-case VALIS/STARE ratio, range 25-74; the ratio of the two medians is 45), whereas STARE used 2.8-fold the CPU time of VALIS (median of the per-case ratios, range 1.1-7.2; the ratio of the two medians is 2.4). The STARE peak is the high-water mark of its largest single stage job and the VALIS peak a sampled sum over a process tree (see above); measured with the sampled instrument as one 4-CPU job per round pair, STARE peaked at 2.6 GB per case (below). Because STARE ran on up to 364 CPUs at once and VALIS on 4, wall-clock time is not an equal-resource comparison; CPU time is. Per-method costs are listed in Supplementary Table 2.

The aggregate memory of STARE tile tasks running concurrently on one node was not measured. Run instead as one 4-CPU job per round pair, with all stages in sequence inside the job and the pairs one after another, STARE registered a case in 2.0 h (median; 0.35-5.6 h), or 2.6 h including writing (0.46-6.0 h), with 7.8 CPU-h (1.3-21.7) and a peak RSS of 2.6 GB (2.3-2.9 GB), and reached the same matched-pair nuclear Dice as the parallel run in all 64 round pairs.

The synthetic matrix of Methods was used to measure how cost scales with slide size: peak RSS against slide size (Fig. 2c), with VALIS at its defaults (the reported row) and at the high-resolution example of its documentation. The deformation of each moving round was four sine modes of 1 mm wavelength whose amplitudes sum to 5 µm, the same in micrometers at every size. The 4,096 px lower bound of the matrix is set by VALIS, which rejects inputs at or below its non-rigid working size. The reference frames of the cohort measure 13,107-40,755 px on the short side and 14,950-72,090 px on the long side, so the largest cohort slide is longer than the 65,536 px end of the matrix on one side but smaller in area. Synthetic images do not reproduce the tissue coverage that decides which STARE correlation windows are skipped (below 25% tissue) or the keypoint density that sets the cost of VALIS, so the matrix shows how peak RSS (Fig. 2c) and wall-clock time (Extended Data Fig. 4) scale with slide size, not the cost of either method on tissue, and no accuracy comparison was drawn from it.

#### Supplementary Note 8. Other benchmarked methods

The descriptions below state how each method aligns images and therefore which misalignment it can remove.

##### 8.1. ASHLAR

ASHLAR^11^ stitches and registers cyclic images from raw microscope FOVs. It models a slide as a grid of rigid FOVs and estimates one translation per FOV, never a deformation. It stitches the reference cycle by phase correlation of neighboring FOVs on their overlap, discards pairs whose correlation error exceeds a threshold drawn from a permutation null or whose shift exceeds the maximum shift (default 15 µm), places the FOVs along the spanning tree of the remaining pairs and the rest by a linear model of stage position, and then aligns each later cycle to the reference by one coarse offset between cycles followed by the same per-FOV registration. A FOV with an infinite error, a zero offset or a shift beyond the maximum shift is placed by the linear model. The mosaic is pasted at sub-pixel positions with cross-faded overlaps.

Our rounds exist only as stitched WSIs, so every round of a case was re-cut on one grid of 1,950 px pseudo-FOVs at a 1,755 px pitch (10% overlap), with edge pseudo-FOVs zero-padded (the acquisition FOV is 2,048 px with 10% overlap; the 1,950 px pseudo-field is the size the benchmark cuts). Gaussian noise of s.d. 0.2% of the 1st-99th percentile range (at least 3 counts) was added to the reference pseudo-FOVs because, on overlaps of identical pixels, the error metric of ASHLAR can fail on a rounding difference.

ASHLAR 1.20.0 was run with its own command once per case, with the tile patterns of the reference and moving rounds, -c set to the nuclear channel and -m 15 (the default maximum shift, µm), and no other option.

##### 8.2. PALOM

PALOM16 2026.4.1 has no block-size parameter: a block is one storage block of the reference file, 2,048 px (666 µm) on our slides. Block shifts are estimated at the Aligner default upsample = 1, that is, to the whole pixel, on Laplacian-filtered blocks (sigma = 0). A block whose shift disagrees with a linear trend fitted over the block grid is assigned the trend prediction, which can be fractional. Everything inside a storage block moves together, and neighboring storage blocks can shift by different amounts. The registered image can therefore tear at a storage-block edge, and neither deformation within a storage block nor misalignment below one pixel is corrected for blocks with a measured shift. No PALOM run fell back to the identity transform on the cohort (0 of 64 round pairs).

##### 8.3. DeeperHistReg (RegWSI)

RegWSI^10^, distributed in the DeeperHistReg package^9^ (version 1.0.1), is a deformable method developed for brightfield histology. It estimates one dense displacement field per slide pair, optimized for that pair alone (see Methods). The reported row used the default_initial_nonrigid_high_resolution preset on CPU with the fluorescence setting, set by the benchmark: pad_value = 0 and flip_intensity = False, so the fluorescence image is neither padded with white nor inverted. The image written by DeeperHistReg 1.0.1 is offset from its estimated displacement field by half the downsampling factor plus a padding term (about 1-3 µm on these slides); the reported row is scored on that image, as a user receives it. The preset loads both slides at one-fifth of full resolution (loading ratio 0.2) and downsamples them so that the short side is at most 8,192 px. At 0.325 µm/px, one-fifth of full resolution gives 1.6 µm per working pixel, and the 8,192 px cap does not bind on our slides, whose short sides are at most 40,755 px (8,151 px at one-fifth), so the working pixel was 1.62-1.63 µm in every round pair. Structure finer than one working pixel, five full-resolution pixels, may therefore not be recovered.

### Supplementary Tables

**Supplementary Table 1 | STARE parameters. Tile core, range gate, output tile, overview-image size, lattice stride, correlation window, read margin and memory requests of the default configuration, used for the cohort; rows marked derived follow from the others. Memory requests are per task on the first attempt and scale with the attempt number on retry (see Supplementary Note 2).**

| Parameter | Value |
| --- | --- |
| reg_tiled_tile, tile core (px) | 2,048 |
| reg_tiled_halo, range gate (px; reg_tiled_max_disp defaults to it) | 256 |
| reg_tiled_out_tile, output tile (px) | 1,024 |
| reg_tiled_coarse_max_dim, overview image (px) | 1,024 |
| reg_tiled_stride, lattice stride (px) | 64 |
| Correlation window (px; derived, 2 × stride) | 128 |
| Read margin (px; derived, 3 × stride) | 192 |
| Read window (px; derived, tile core + 2 × read margin) | 2,432 |
| Memory request, anchor (GB) | 2 |
| Memory request, tile task (GB) | 4 |
| Memory request, slide-wide solve (GB) | 2 |
| Memory request, resampling task (GB) | 4 |

**Supplementary Table 2 | Registration benchmark configurations and results.** All configurations started from the same converted rounds and were scored on n = 64 round pairs from eight cases, the eight moving rounds of the nine-round protocol in each case (see Supplementary Note 6). The cost columns are those of the runs as performed, which also registered the two stains outside the protocol. The first six rows are those of Fig. 3. Terminal stage, the stage at which the configuration is scored. Matched fraction, median of matched pairs over the smaller of the two nucleus counts. Matched-pair nuclear Dice was computed on StarDist nuclei expanded by 10 px; Dice on bare nuclei is given in Supplementary Note 6. Residual centroid distance, per-pair median distance between the centroids of matched nuclei after registration, over all 64 round pairs; the median over pairs of the per-pair 90th percentile (p90) is given in Notes. Medians and IQRs of accuracy are over round pairs. Peak RSS (host memory for GPU rows), CPU time and GPU time are per case, as median and range over the eight cases (see Supplementary Note 7). Wall, wall-clock time per case. OOM, killed for memory at 16 GB and rerun at 64 GB. -, not applicable.

| Method | Configuration | Terminal stage | n pairs | Matched fraction | Matched-pair nuclear Dice, median (IQR) | Residual centroid distance, median (IQR), µm | Peak RSS per case, GB, median (range) | CPU time per case, h, median (range) | Notes (GPU-h, OOM reruns, instrument) |
| --- | --- | --- | --- | --- | --- | --- | --- | --- | --- |
| Unregistered | Moving round in its native frame | Native | 64 | 0.63 | 0.51 (0.49-0.51) | 3.65 (3.43-3.75) | - | - | Reported row; p90 6.14 µm |
| STARE | stare-registration 1.3.0; default parameters (2,048 px tile core, 64 px stride) | Refined (M0 plus tiled non-rigid field) | 64 | 0.93 | 0.84 (0.82-0.86) | 0.63 (0.49-0.73) | 0.7 (0.68-1.2) | 3.3 (0.6-7.5) | Reported row; regbench; no OOM; wall 0.18 h (0.03-0.54) with pairs in parallel, 1.5 h (0.23-4.9) in sequence; resampling-task peak 1.6 GB (0.6-2.4); p90 3.11 µm |
| VALIS | valis-wsi 1.2.0 as shipped; default register() | Non-rigid | 64 | 0.93 | 0.80 (0.76-0.83) | 0.96 (0.83-1.28) | 31.6 (17.2-51.4) | 1.4 (0.4-1.8) | Reported row; regbench; no OOM; one run per case; wall 0.55 h (0.17-0.76); p90 3.23 µm |
| PALOM | 2026.4.1 documented recipe; affine from 4,000 ORB keypoints, then one shift per 2,048 px storage block | Block-refined | 64 | 0.93 | 0.80 (0.78-0.82) | 1.06 (0.85-1.20) | 5.4 (1.8-7.7) | 0.4 (0.1-0.5) | Reported row; regbench; no OOM; wall 0.12 h (0.03-0.16) in sequence; p90 3.29 µm |
| DeeperHistReg | 1.0.1; high-resolution preset (8,192 px); fluorescence setting; CPU; scored on the written image | Non-rigid (written image) | 64 | 0.94 | 0.77 (0.71-0.79) | 1.33 (1.20-1.84) | 13.5 (5.0-20.2) | 36.4 (6.2-58.1) | Reported row; regbench; killed at the first memory rung and rerun in 10 pairs (all case 5456), 14.0 CPU-h used (16.1 reserved) in the failed attempts; wall 10.4 h (1.7-17.1) in sequence; p90 3.13 µm |
| ASHLAR | 1.20.0; 1,950 px pseudo-FOVs at 1,755 px pitch; reference noise 0.2%; maximum shift 15 µm | Field placement | 64 | 0.93 | 0.76 (0.69-0.80) | 1.30 (1.08-1.94) | 6.6 (1.9-9.5) | 0.4 (0.1-0.6) | Reported row; one run per case; regbench; killed at the first memory rung and rerun in one case (5456), 2.6 CPU-h used (8.0 reserved) in the failed attempt; wall 0.37 h (0.09-0.55); p90 3.78 µm |
| STARE | Anchor only: rigid anchor M0 read from the reported STARE run | Rigid (M0) | 64 | 0.90 | 0.57 (0.52-0.66) | 3.20 (2.45-3.45) | - | - | Same launch as the reported STARE row, no separate cost; p90 5.53 µm |
| VALIS | valis-wsi 1.2.0; register(), rigid stage | Rigid | 64 | 0.85 | 0.52 (0.50-0.67) | 3.37 (2.22-3.78) | - | - | Same run as the reported VALIS row, no separate cost; p90 5.73 µm |
| VALIS | valis-wsi 1.2.0; register() then register_micro() at its default 4,096 px | Micro non-rigid | 64 | 0.83 | 0.52 (0.51-0.64) | 3.35 (2.42-3.66) | 46.3 (30.4-68.3) | 1.8 (0.6-2.3) | regbench; no OOM; one run per case; wall 0.70 h (0.24-0.97); p90 5.71 µm |
| VALIS | valis-wsi 1.2.0; high-resolution example of its documentation, rigid stage (MicroRigidRegistrar) | Rigid | 64 | 0.92 | 0.69 (0.58-0.77) | 2.13 (1.32-3.17) | - | - | Same run as the high-resolution row below, no separate cost; p90 4.37 µm |
| VALIS | valis-wsi 1.2.0; high-resolution example, non-rigid stage | Non-rigid | 64 | 0.93 | 0.81 (0.77-0.83) | 0.96 (0.83-1.30) | 33.7 (18.1-51.1) | 2.4 (0.7-3.3) | regbench; no OOM; cost of the run up to this stage; wall 0.79 h (0.24-1.00); p90 3.25 µm |
| VALIS | valis-wsi 1.2.0; high-resolution example, then register_micro() at 0.25 of the longest side of the smallest slide | Micro non-rigid | 64 | 0.88 | 0.63 (0.57-0.66) | 2.53 (2.17-3.26) | 81.7 (29.8-106.4) | 4.2 (1.0-5.2) | regbench; no OOM; one run per case; wall 1.51 h (0.38-1.90); p90 5.15 µm |
| ASHLAR (anchored) | 1.20.0; as the reported ASHLAR row, with the moving pseudo-FOVs placed by STARE M0 before ASHLAR ran | Field placement | 64 | 0.92 | 0.76 (0.69-0.79) | 1.31 (1.07-1.79) | 6.5 (1.9-9.4) | 0.5 (0.1-0.8) | One run per case; regbench; killed at the first memory rung and rerun in one case (5456), 3.4 CPU-h used (11.0 reserved) in the failed attempt; wall 0.42 h (0.09-0.72); p90 3.76 µm |
| PALOM | 2026.4.1; affine stage only | Affine | 64 | 0.92 | 0.69 (0.61-0.74) | 2.17 (1.62-2.79) | 1.0 (0.6-1.1) | < 0.05 | regbench; no OOM; p90 4.26 µm |
| DeeperHistReg | 1.0.1; high-resolution preset; default setting; CPU; written image | Non-rigid (written image) | 64 | 0.93 | 0.76 (0.71-0.79) | 1.33 (1.21-1.85) | 13.2 (4.8-20.4) | 36.3 (6.1-57.5) | regbench; killed at the first memory rung and rerun in 12 jobs (10 of case 5456, one each of cases 046 and 36766), 20.6 CPU-h used (23.5 reserved) in the failed attempts; wall 10.4 h (1.7-16.8) in sequence; p90 3.17 µm; 63 pairs (one with no centroid distance) |
| DeeperHistReg | 1.0.1; high-resolution preset; default setting; GPU (NVIDIA H200); written image | Non-rigid (written image) | 64 | 0.94 | 0.76 (0.71-0.79) | 1.33 (1.20-1.84) | 3.7 (2.3-4.9), host | 0.6 (0.2-0.7) | GPU row; 0.23 GPU-h (0.11-0.27); regbench; killed at the first memory rung and rerun in one job (case 36766); p90 3.18 µm |
| DeeperHistReg | 1.0.1; high-resolution preset; fluorescence setting; GPU (NVIDIA H200); written image | Non-rigid (written image) | 64 | 0.94 | 0.77 (0.71-0.79) | 1.33 (1.20-1.84) | 3.8 (2.3-4.8), host | 0.6 (0.2-0.7) | GPU row; 0.24 GPU-h (0.11-0.33); regbench; no OOM; p90 3.13 µm |

Two further variants were not scored and have no rows: plain and M0-placed ASHLAR without the 0.2% reference-tile noise (labeled clean in the harness).

**Supplementary Table 3 | VALIS 1.2.0 benchmark parameters.** VALIS 1.2.0 as run in the benchmark (see Supplementary Notes 3.1 and 6): registration.Valis() is called with the slides of a patient and the reference slide only, so every registration parameter is the valis-wsi default.

| Setting | Value | Note |
| --- | --- | --- |
| max_processed_image_dim_px | 512 (valis-wsi default) | Rigid-stage working size |
| max_non_rigid_registration_dim_px | 2,048 (valis-wsi default) | Non-rigid working size |
| Non-rigid registrar | OpticalFlowWarper (valis-wsi default) | Dense optical-flow displacement field |
| Reference slide | reference_img_f | The reference round; the one constructor argument set |
| align_to_reference / crop | False / reference (valis-wsi defaults; the crop defaults to the reference frame when a reference slide is given) | Rounds aligned serially toward the reference slide; output cropped to the reference frame |
| create_masks | valis-wsi default |  |
| Warp interpolation | Bicubic (writer default) | Level-0 warp; alternatives bilinear, nearest |
| Registration channel | DAPI, chosen by VALIS | VALIS's own match on the channel name 'dapi' |
| Container | bolt3x/mirage-valis120:1.0.0, built from cdgatenbee/valis-wsi:1.2.0 (digest-pinned) with the harness's slide reader and codecs added (tifffile pinned to 2025.5.10) | valis-wsi 1.2.0 |
| Resources | One 4-CPU job per case, memory ladder from 256 GB | Fixed 10 GB Java heap; no VALIS job was rerun (see Supplementary Note 7) |
| valis-wsi 1.2.0 as shipped (upstream default / high-resolution example) | Run; register() is the reported benchmark row | Upstream default: register() with rigid 512 px and non-rigid 2,048 px, register_micro() at 4,096 px; high-resolution example: MicroRigidRegistrar, register_micro() at 0.25 of the longest side of the smallest slide |

**Supplementary Table 4 | Quantification settings and marker assignment.** Settings used for quantification and the markers used for phenotype calling.

| Setting or marker | Value |
| --- | --- |
| quantify_compartments | true |
| expanded_quantification | false |
| Statistic used for gating | Median |
| seg_expand_distance | 10 px (StarDist and CellSAM backends only) |
| Markers gated, immune axis | CD45, CD3, CD8, CD4, FOXP3, CD56, GZMB |
| Markers gated, non-immune axis | αSMA, pan-cytokeratin, vimentin |
| Markers imaged, not gated | CD163, CD14, CD74, L1CAM, p53, PD-L1, PD-1, ARID1A |
| Compartment used for gating | Whole cell, for every marker |

### Supplementary References

1. Bolognesi, M. M. et al. Multiplex staining by sequential immunostaining and antibody removal on routine tissue sections. *J. Histochem. Cytochem.* **65**, 431-444 (2017). https://doi.org/10.1369/0022155417719419
2. Hsu, J., Nguyen, K. T., Bujnowska, M., Janes, K. A. & Fallahi-Sichani, M. Protocol for iterative indirect immunofluorescence imaging in cultured cells, tissue sections, and metaphase chromosome spreads. *STAR Protoc.* **5**, 103190 (2024). https://doi.org/10.1016/j.xpro.2024.103190
3. Lin, J.-R. et al. Highly multiplexed immunofluorescence imaging of human tissues and tumors using t-CyCIF and conventional optical microscopes. *eLife* **7**, e31657 (2018). https://doi.org/10.7554/eLife.31657
4. Gatenbee, C. D. et al. Virtual alignment of pathology image series for multi-gigapixel whole slide images. *Nat. Commun.* **14**, 4502 (2023). https://doi.org/10.1038/s41467-023-40218-9
5. Garcia, D. Robust smoothing of gridded data in one and higher dimensions with missing values. *Comput. Stat. Data Anal.* **54**, 1167-1178 (2010). https://doi.org/10.1016/j.csda.2009.09.020
6. Schmidt, U., Weigert, M., Broaddus, C. & Myers, G. Cell detection with star-convex polygons. In *Medical Image Computing and Computer Assisted Intervention - MICCAI 2018* (eds Frangi, A. F., Schnabel, J. A., Davatzikos, C., Alberola-López, C. & Fichtinger, G.) *Lecture Notes in Computer Science* Vol. 11071, 265-273 (Springer, 2018). https://doi.org/10.1007/978-3-030-00934-2_30
7. Bankhead, P. et al. QuPath: open source software for digital pathology image analysis. *Sci. Rep.* **7**, 16878 (2017). https://doi.org/10.1038/s41598-017-17204-5
8. Chen, Y.-A., Watson, C. & Beštak, K. PALOM: piecewise alignment for layers of mosaics. Version 2026.4.1. GitHub https://github.com/labsyspharm/palom (2026). https://doi.org/10.5281/zenodo.17039346
9. Wodzinski, M., Marini, N., Atzori, M. & Müller, H. DeeperHistReg: robust whole slide images registration framework. Preprint at https://doi.org/10.48550/arXiv.2404.14434 (2024).
10. Wodzinski, M., Marini, N., Atzori, M. & Müller, H. RegWSI: whole slide image registration using combined deep feature- and intensity-based methods: winner of the ACROBAT 2023 challenge. *Comput. Methods Programs Biomed.* **250**, 108187 (2024). https://doi.org/10.1016/j.cmpb.2024.108187
11. Muhlich, J. L. et al. Stitching and registering highly multiplexed whole-slide images of tissues and tumors using ASHLAR. *Bioinformatics* **38**, 4613-4621 (2022). https://doi.org/10.1093/bioinformatics/btac544
